# Spatial Regulation of Heterochromatin Domains in the Mammalian Oocyte Genome

**DOI:** 10.64898/2026.12.28.777221

**Authors:** Claudia Baumann, Xiangyu Zhang, Maria M. Viveiros, Rabindranath De La Fuente

## Abstract

Functional differentiation of chromatin structure is essential to confer the mammalian oocyte with both meiotic and developmental potential. Mammalian oocytes undergo striking changes in large-scale chromatin organization in preparation for meiosis onset. However, whether large-scale chromatin remodeling affects the formation of heterochromatin domains and the unique spatial organization of the oocyte genome is not known. Using genome-wide, in situ nuclease resistant chromatin sequencing we detected 737 heterochromatin domains in mouse oocytes. We identified 6 protected domains specific to the surrounded nucleolus (SN) oocytes mapping to autosomes 3,7,17 and the X-chromosome, harboring 197 genes enriched for functions in tryptophan, choline metabolism and lysine degradation, including a multi-gene cluster on chromosome 17 containing the maternally imprinted IGF2r, in addition to non-coding RNAs and SnoRNAs. Oocyte heterochromatin domains have a median size of 1.095 megabases, are enriched for H3K9me3 and align with annotated nucleolus associated domains (NADs). Notably, surrounded nucleolus (SN) oocytes exhibit an increase (log2-fold change=1.9) in the size of heterochromatin domains as well as increased NAD formation, with SN-NADs accounting for 32.5% of the oocyte genome and containing multiple genes associated with developmental and neuronal functions, metabolic pathways, rRNA synthesis and SnoRNAs. Our studies provide evidence indicating that the spatial reorganization of transcriptionally repressive heterochromatin domains during karyosphere formation promotes the formation of nucleolar associated domains (NADs) in the oocyte genome. Notably, oocyte heterochromatin domains harbor critical maternally imprinted loci as well as metabolic, developmental and neuronal genes, while Lamin B1 function is required for maintenance of large-scale chromatin organization and nucleolar integrity.

## Introduction

The mammalian cell nucleus is organized into distinct and functionally specialized compartments that are essential to regulate nuclear architecture, developmental control of gene expression and maintenance of chromosome stability ^1^. The transcriptionally active euchromatin compartment is gene rich, accessible to transcription factors and marked by active histone modifications. In contrast, the heterochromatin compartment is organized as highly compact transcriptionally repressive nuclear domains that are essential for silencing of repetitive elements, formation of centromeric and pericentric heterochromatin and maintenance of chromosome stability ^1^. Mouse pericentric heterochromatin domains are formed by tandem arrays of major satellite DNA repeats of approximately 6 mega bases in length ^2, 3^. In germinal vesicle stage oocytes, major satellite DNA from several homologous chromosomes coalesces into a highly compact globular chromocenter ^4^. Importantly, live cell imaging indicates that chromocenter formation is highly dynamic in pre-ovulatory oocytes and essential for accurate chromosome segregation during meiosis ^4^.

Analysis of 3-D genome architecture using chromatin conformation assays (Hi-C) revealed that chromatin fiber folding and chromosome packaging follow a hierarchical topographical organization at different scales, providing critical insight into the basic principles of nucleosome organization and the regulation of local chromatin interactions ^5,6^. However, in contrast to recent advances in our understanding of the basic mechanisms that regulate nucleosome clutch formation and subsequent mesoscale chromatin organization into nanodomains spanning 200-300 nanometers ^7, 8^, the cellular and molecular mechanisms that regulate heterochromatin formation and large-scale chromatin organization to enable the progressive assembly of individual chromatin fibers into a highly compact metaphase chromosome remain poorly understood. Hence, the regulation of some of the most critical levels of large-scale chromatin organization, as well as the response of heterochromatin domains to developmental transitions during meiosis and the oocyte to embryo transition remain unknown.

Both human and mouse oocytes undergo striking changes in large-scale chromatin organization and nuclear architecture in preparation for meiotic resumption. Remodeling of chromatin from a highly decondensed non-surrounded nucleolus configuration (NSN) into the surrounded nucleolus (SN) configuration in the oocyte nucleus leads to the formation of a peri-nucleolar heterochromatin rim also known as the karyosphere. Formation of this highly specialized and evolutionarily conserved nuclear structure is an essential step to confer the mammalian oocyte with both meiotic and developmental potential ^9-11^. We recently conducted the first super-resolution analysis of large-scale chromatin remodeling during the transition into the SN configuration in mouse pre-ovulatory oocytes ^4^. Live cell imaging of major satellite DNA using fluorescent transcriptional activator-like effectors (MajSat-TALEs) revealed that pericentric major satellite DNA from several homologous chromosomes coalesces into chromocenters and become organized as highly condensed heterochromatin domains. In NSN oocytes, chromocenters are distributed throughout the nucleoplasm, including the nuclear periphery and may establish physical interactions with adjacent chromocenters ^4^. In contrast, in SN oocytes, chromocenters are highly dynamic and may fuse or split before establishing a physical association with the nucleolus-like body where they remain as individual, clearly distinct, globular heterochromatin domains anchored to the nucleolus, while the karyosphere is formed by a rim of histone H2B labeled chromatin that may become heterochromatic and completely surrounds the nucleolus ^4^.

Notably, this contrasts with previous observations based on diffraction-limited confocal microscopy, in which chromocenters were thought to form a complete ring around the nucleolus-like body at the germinal vesicle stage ^12^. The molecular mechanisms regulating the timely remodeling of chromocenter organization and nuclear architecture in preparation for meiotic resumption in pre-ovulatory oocytes are not well defined. Importantly, the effect of large-scale chromatin remodeling on the establishment of the unique genome compartmentalization of the oocyte nucleus is not known.

Heterochromatin formation is a major determinant of nuclear compartmentalization^13^. Importantly, recent evidence indicates that heterochromatin domains of different sizes can shape the mammalian genome and play a critical role in 3-D genome organization, maintenance of genome stability and silencing of developmentally regulated genes ^14, 15^. Heterochromatin domains are determined by DNA sequence ^15^, are highly condensed, and marked by transcriptionally repressive histone marks ^15^. Both, the nuclear lamina as well as the nucleolus, are known to regulate heterochromatin formation in somatic cells ^16, 17^. Thus, the unique nucleolus-like body of mammalian oocytes may have a specialized role in heterochromatin formation and genome compartmentalization during meiosis and the oocyte to embryo transition ^4^. Yet, little is known about how DNA is organized around the nucleolus-like body during karyosphere formation, its sequence composition, potential gene density or epigenetic modifications.

Here, we used in situ nuclease resistant chromatin sequencing (Protect-seq) ^18^, to conduct a genome-wide analysis of heterochromatin domains in pre-ovulatory mouse oocytes in combination with acute, Trim 21-dependent proteasomal degradation ^19^ of Lamin B1 to determine the role(s) of karyosphere formation and the nuclear lamina on genome organization. Our results provide evidence that karyosphere formation enhances the nucleolar association of heterochromatin domains harboring critical developmental and neuronal genes, while Lamin B1 function regulates large-scale chromatin organization and nucleolar integrity in mouse oocytes. These studies reveal specialized nucleolar and nuclear lamina contributions to genome organization in the mammalian oocyte.

## Results

### Large-scale chromatin remodeling in the oocyte nucleus is associated with a reduction in chromatin-nuclear lamina interactions and enhanced nuclear envelope dynamics

Structural proteins of the nuclear lamina such as Lamin B1 are essential to regulate chromatin-nuclear membrane interactions in human somatic cells ^20^. Importantly, nuclear lamins play a critical role in regulating the distribution of both facultative and constitutive heterochromatin and hence may have a direct impact on the regulation of chromatin architecture ^16, 17^. Therefore, we used live cell imaging to compare nuclear envelope dynamics and the extent of chromatin nuclear-lamina interactions between oocytes that exhibit the non-surrounded nucleolus (NSN) and surrounded nucleolus (SN) chromatin configuration.

Live-cell imaging was conducted following microinjection of pre-ovulatory oocytes with capped mRNAs encoding for a recombinant EGFP-Lamin B1 protein ^21^ for real-time analysis of nuclear envelope dynamics and histone H2B-RFP to assess chromatin-nuclear lamina interactions. In NSN oocytes, chromatin exhibited a highly decondensed configuration and occupied the entire germinal vesicle. Thus, chromatin fibers labeled with H2B-RFP establish a continuous network of contacts with the nuclear lamina throughout the entire oocyte nucleus (Figure 1A, Inset (arrowheads), Suppl. Movie 1). In oocytes with the SN configuration, the nucleolus-like body (asterisk) exhibits a pronounced H2B-labeled chromatin rim and a polar migration towards the nuclear membrane, while condensed chromatin fibers projecting outwards from the nucleolus exhibit only limited points of contact with the nuclear lamina (Figure 1 A, Inset (arrowhead), Suppl. Movie 2), leading to the formation of an ample inter-chromatin (IC) space (Figure 1 A). Importantly, maximum intensity projections of confocal microscopy image scans on the Z-plane and 3-D renderings of live oocytes revealed that decondensed chromatin occupies most of the volume of the germinal vesicle and establishes extensive chromatin-nuclear lamina contacts in NSN oocytes (Figure 1 B). In contrast, SN oocytes exhibit reduced chromatin-nuclear lamina interactions due to large-scale chromatin condensation that results in the formation of multiple and dynamic folds in the nuclear envelope (Figure 1B).

**Figure 1.**
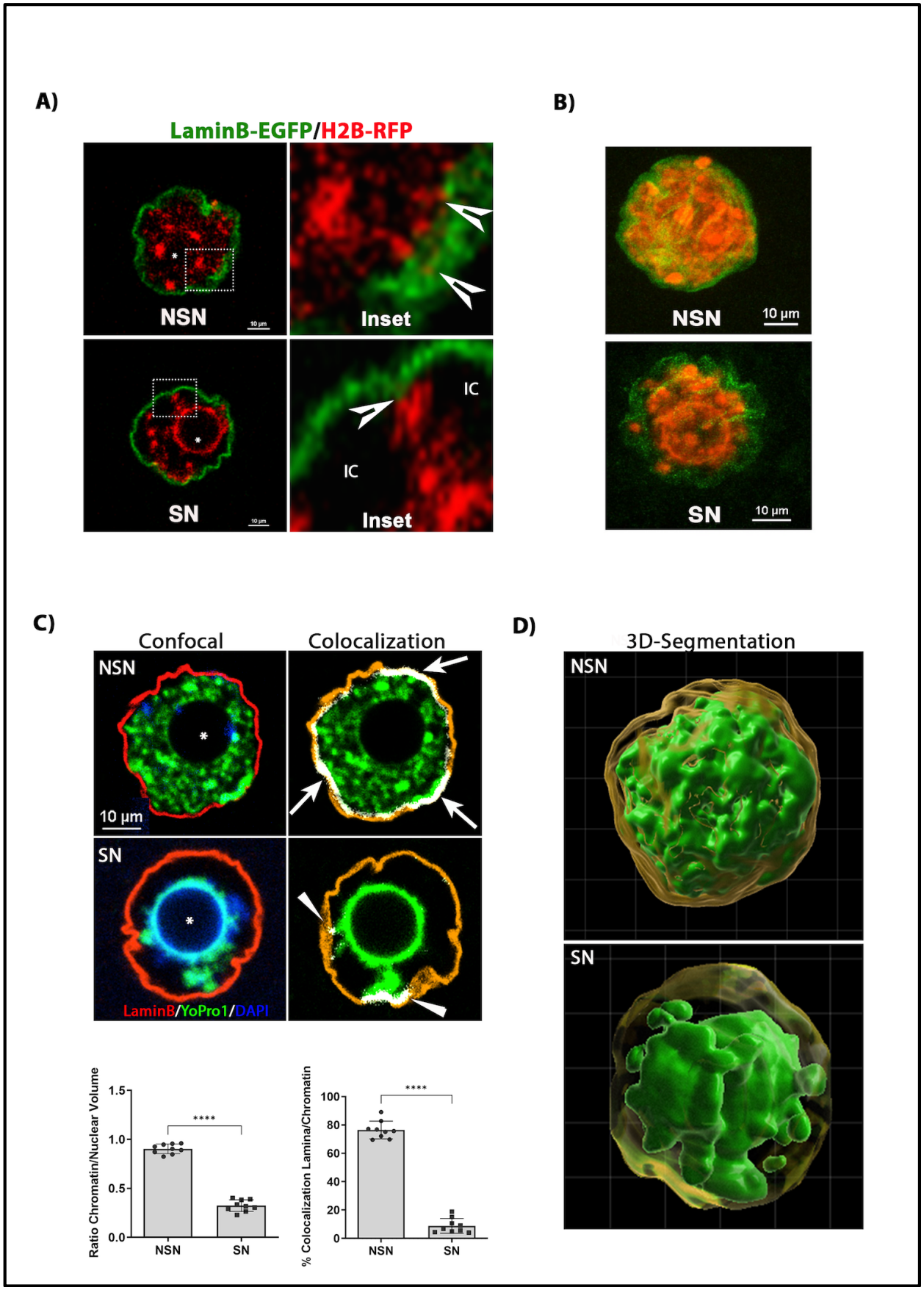
Changes in chromatin-nuclear lamina interactions and chromatin-nuclear volume ratio between NSN and SN oocytes. **A)** Live-cell imaging of chromatin-nuclear membrane interactions in non-surrounded nucleolus (NSN) oocytes and surrounded nucleolus (SN) oocytes. Histone H2B (red), Lamin B1 (green). Chromatin occupies the entire germinal vesicle in NSN oocytes and thus establishes multiple points of contact with the nuclear membrane (arrowheads; Inset). In SN oocytes, chromatin surrounds the nucleolus-like body (*) leading to the formation of areas of inter-chromatin (IC) space with only limited points of contact with the nuclear membrane (arrowhead; Inset). **B)** Confocal microscopy of live oocyte 3-D renderings showing that in NSN oocytes, decondensed chromatin occupies most of the volume of the germinal vesicle. In contrast, SN oocytes exhibit reduced chromatin-nuclear lamina interactions. **C)** Quantification of chromatin-nuclear lamina contacts in fixed oocytes using IMARIS segmentation. Lamin B1 (red), DNA stained with YO-PRO-1 (green). Surrounded nucleolus oocytes exhibit a significant reduction (p<0.001) in the chromatin-nuclear volume ratio as well as the co-localization of Lamin B1 with chromatin (p<0.001). Data presented as the mean ± S.D. of three independent experimental replicates with (n=9) oocytes per group. Scale bars=10 μm. **D)** A representative example of 3-D renderings of Lamin B1 and chromatin volume (green) using IMARIS.

The chromatin-nuclear volume fraction (CVF) is defined by the ratio between the volume of chromatin to the total nuclear volume and it provides a quantitative parameter to measure changes in large-scale chromatin organization and nuclear architecture ^22^. Thus, we compared changes in chromatin-nuclear volume fraction between NSN oocytes and SN oocytes. The nuclear envelope was detected in whole-mount oocytes using a Lamin B1 antibody (red) and chromatin was counterstained with YO-PRO-1 (green) for maximum contrast (Figure 1 C, Suppl. Movies 3-4). Quantification of the nuclear lamina and chromatin volumes on 3-D renderings of whole-mount oocytes using IMARIS revealed a significant decrease (P<0.001) in the average chromatin to nuclear volume ratio (0.3236±0.059) in SN oocytes (n=9) compared to NSN (n=9) oocytes (0.9028±0.049) indicating extensive changes in large-scale chromatin compaction, while the nuclear volume remains constant in SN oocytes (Figure 1 C-D, Suppl. Movies 3-4). Notably, the extent of nuclear lamina co-localization with chromatin fibers (arrowheads) significantly decreased (P<0.001) in SN oocytes (8.8%) compared to NSN oocytes (76.4%; arrows; Fig. 1 C). These results indicate that large-scale chromatin remodeling into the SN configuration leads to a significant reduction in chromatin volume, and that changes in chromatin condensation around the nucleolus-like body during karyosphere formation are associated with a significant reduction in chromatin-nuclear lamina interactions in the oocyte genome.

To determine whether a reduction in chromatin-nuclear lamina contacts affects nuclear envelope dynamics, we used live cell imaging to quantify and compare the average membrane displacement between NSN and SN oocytes (Figure 2 A). Live cell imaging of Lamin B1 (green) over a 2-hour period revealed significant differences in nuclear envelope dynamics with a higher (P<0.005) average membrane displacement in SN (7.059±0.92 μm) compared to NSN oocytes (4.777±0.6202 μm) (Figure 2 A-B). These findings provide evidence that large-scale chromatin condensation during the SN transition is associated with increased mobility of the nuclear lamina in developmentally competent SN oocytes.

**Figure 2.**
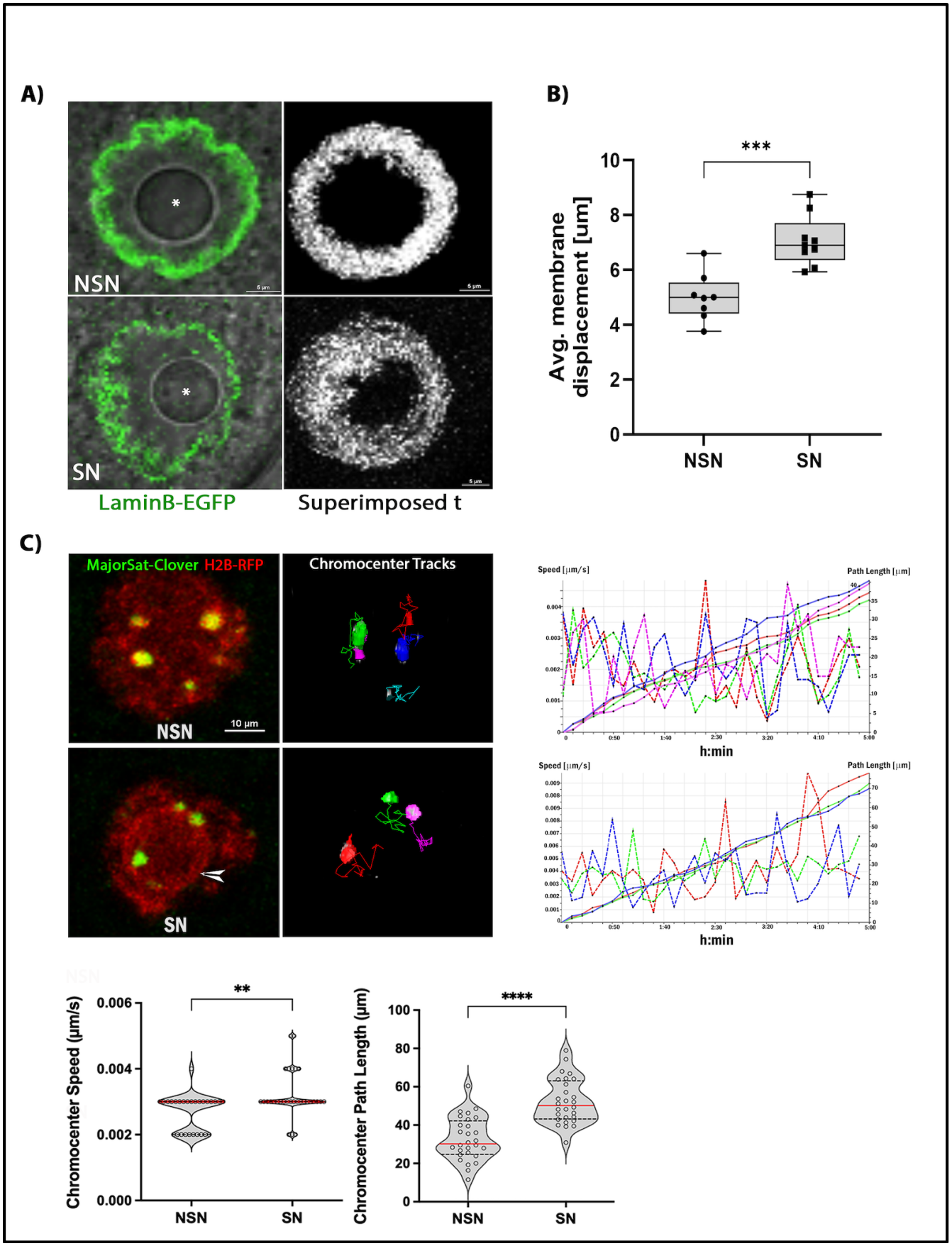
Live-cell imaging of nuclear envelope dynamics and chromocenter mobility in NSN and SN oocytes. **A)** Live-cell imaging to quantify membrane displacement during a 2-hour interval in pre-ovulatory oocytes. Lamin B1 (green). Scale bars=5 μm. **B)** SN oocytes exhibit a significant increase (P<0.005) in the average membrane displacement. Boxplots indicate the mean, min, max as well as the 25^th^ and 75^th^ percentile of n=8 (NSN) and n=9 (SN) oocytes. **C)** Analysis of chromocenter mobility in live oocytes. Chromocenters are labeled with a major satellite TALE probe (green) and chromatin is stained with H2B red fluorescent protein. Note the presence of compact globular chromocenters associated with the nucleolus-like body in live SN oocytes and the chromatin rim around it, labelled only with H2B-RFP (arrowhead). SN oocytes exhibit a significant (P<0.01) increase in mean chromocenter speed and path length. Data presented as the mean ± S.D. of three independent experimental replicates with (n=28) NSN oocytes and (n=30) SN oocytes. Scale bars=10 μm.

Next, we determined whether changes in nuclear envelope dynamics are associated with changes in chromocenter mobility in SN oocytes. Live-cell DNA tracking allowed for a direct comparison of chromocenter mobility in oocytes with different types of chromatin configuration. Microinjection of a Major Satellite TALE-GFP and Histone H2B-RFP, followed by 3-D object tracking revealed that in NSN oocytes, major satellite DNA (green) aggregates into several globular chromocenters that exhibit oscillatory movements with limited mobility, reaching a total path length of 36-41 microns within a period of 5 hours in a representative NSN oocyte (Figure 2 C and Suppl. Movie 5). In contrast, a representative oocyte with the SN configuration, exhibited enhanced chromocenter mobility and reached a total path length of 70-80 microns during the same time interval (Figure 2 C and Suppl. Movie 6). Quantitative analysis revealed a significant (P<0.01) increase in mean chromocenter speed (0.0032 μm/sec) and increased total path length (mean 52.3 μm) in SN oocytes (n=6) compared to NSN oocytes (n=6; 0.0027 μm/sec) and (32.8 μm), respectively (Figure 2C). Importantly, and consistent with our previous observations on fixed oocytes ^4^, in live SN oocytes, chromocenters remain as compact globular structures (green) that exhibit a dynamic association with the nucleolus-like body, while the peri nucleolar chromatin rim that forms the karyosphere exhibits only H2B staining (Figure 2 C arrowhead). These results indicate that remodeling chromatin into the SN configuration is associated with increased chromocenter mobility. Moreover, our results also provide evidence that in live oocytes, karyosphere formation occurs through a process of large-scale chromatin remodeling and enhanced peri nucleolar association of histone H2B-labeled DNA, suggesting that genomic sequences other than major satellite DNA might become heterochromatic following their association with the peri nucleolar chromatin rim at the karyosphere.

### A role for karyosphere formation in the spatial organization of heterochromatin domains in the oocyte genome

It is well established that karyosphere formation is associated with global transcriptional repression in human and mouse oocytes ^10, 11^. Notably, recent studies indicate that absence of transcription leads to the formation of larger heterochromatin domains in human fibroblasts ^23^, therefore we used an assay for in situ, nuclease-dependent chromatin digestion ^18^, to quantify heterochromatin domains in NSN and SN oocytes.

Previous studies using in situ, nuclease resistant chromatin digestion followed by DNA sequencing (Protect-seq)^18^, demonstrated that the fraction of nuclease resistant chromatin recovered following MNase/DNase digestion, corresponds to heterochromatin domains, thereby providing a genome-wide readout of heterochromatin formation and its spatial organization in the human genome ^18^.

Control, mock-treated (permeabilized) NSN oocytes immunolabelled with the canonical heterochromatin mark, H3K9me3 (red) exhibited the typical decondensed chromatin configuration with brightly labeled globular chromocenters (arrows) as well as diffuse staining throughout the nucleoplasm, while control SN oocytes showed a prominent H3K9me3-labeled peri nucleolar rim and condensed chromatin configuration (Figure 3 A). Digestion of accessible chromatin with MNase/DNase, resulted in a significant loss of H3K9me3 nucleoplasmic staining in NSN oocytes. However, the nuclease-resistant heterochromatin fraction retained H3K9me3 staining, including globular chromocenters (arrowheads) as well as multiple, segments of chromatin fibers throughout the nucleoplasm. Notably, in SN oocytes, nuclease digestion reduced H3K9me3 staining in chromatin fibers associated with the nuclear lamina, but had limited effects on peri nucleolar chromatin, potentially due to the degree of chromatin condensation around the nucleolus-like body that conferred protection from nuclease digestion (Figure 3 A). These results suggest that the process of karyosphere formation may involve a potential mechanism of facultative heterochromatin formation in the oocyte genome.

**Figure 3.**
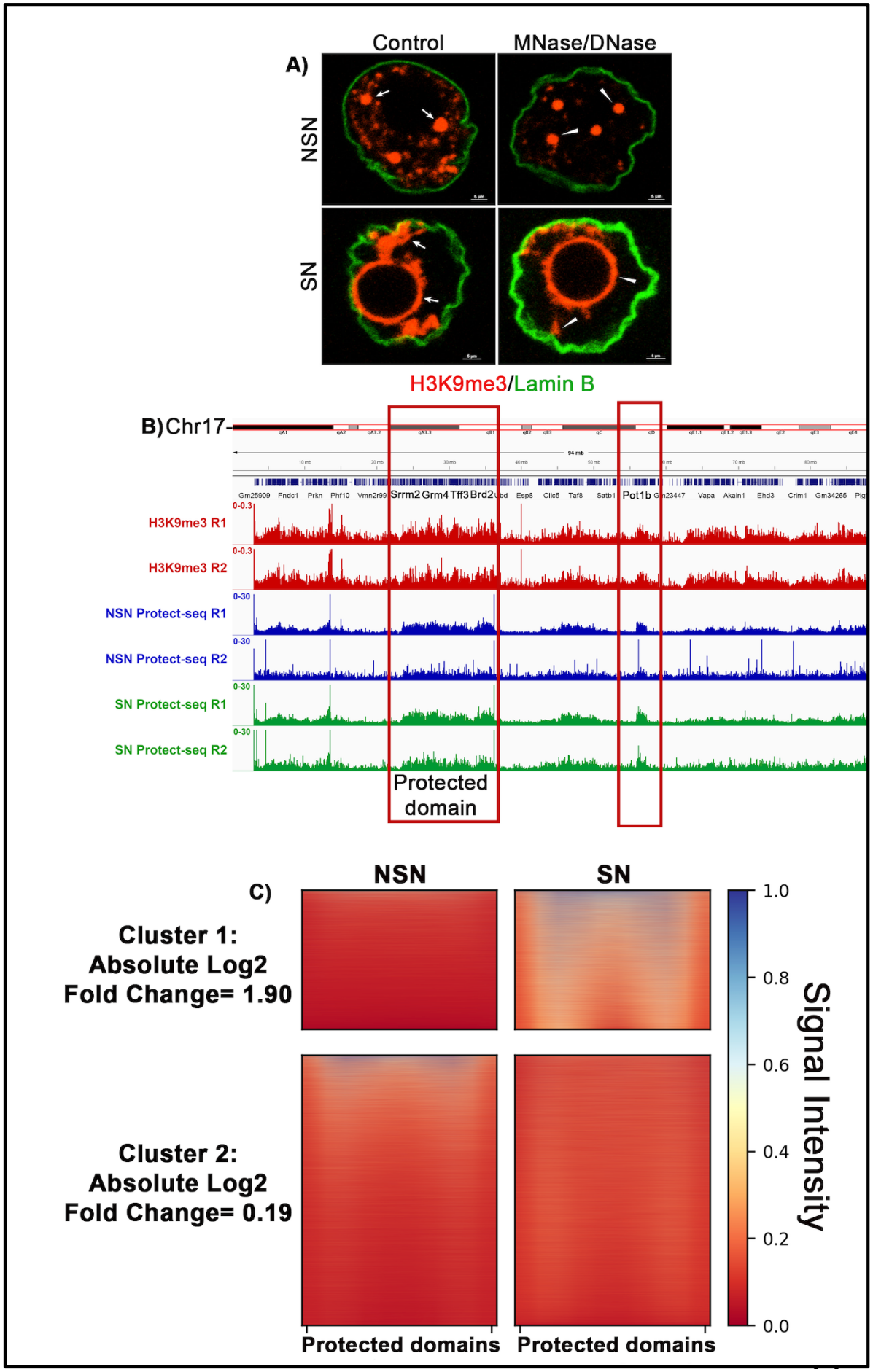
Genome-wide analysis of nuclease resistant heterochromatin domains in pre-ovulatory oocytes. **A)** In situ, nuclease-dependent chromatin digestion in NSN and SN oocytes. Control NSN oocytes exhibit bright H3K9me3 staining (red) at globular chromocenters (arrows) as well as chromatin fibers distributed throughout the nucleoplasm. Enzymatic digestion of accessible chromatin with MNase/DNase enzymes induces extensive loss of H3K9me3 staining, except at nuclease resistant heterochromatin regions such as chromocenters (arrowheads) and multiple segments of chromatin fibers in the nucleoplasm. In contrast, nuclease digestion in SN oocytes had no effect on H3K9me3 staining at the peri nucleolar heterochromatin rim or karyosphere. **B)** Genome browser view of representative protected (heterochromatin) domains on chromosome 17 in NSN and SN oocytes, following sequencing of the nuclease-resistant DNA fraction in two replicates. Heterochromatin domains align with sites of H3K9me3 genome occupancy (red rectangle). H3K9me3 data used for *In Silico* sequence alignment ^27^. **C)** Genome-wide analysis of protected heterochromatin domains in NSN and SN oocytes. Heatmaps of CPM-normalized Protect-seq signal across 1-Kb genomic windows. Biological-replicate coverage tracks were averaged within each oocyte state. Regions were grouped by K-Means clustering of NSN and SN signal profiles. Note the increase in signal intensity in the first cluster of heterochromatin domains in SN oocytes.

To determine the role of karyosphere formation in heterochromatin nuclear compartmentalization, we sequenced the nuclease-resistant DNA fraction to compare protected heterochromatin domains between NSN oocytes and SN oocytes (Figure 3 B). Both, principal component analysis and Pearson’s correlation indicate that the number of heterochromatin domains are very similar between NSN and SN oocytes (Suppl. Figure 1A-B). A genome browser view of representative protected domains (red rectangles) on chromosome 17 revealed that some heterochromatin domains are already established in NSN oocytes and therefore show highly reproducible and almost identical genome localization in SN oocytes (Figure 3 B). These heterochromatin domains harbor critical genes such as the Serine/Arginine repetitive matrix 2 (Srrm2) gene, a master regulator of alternative splicing and a scaffold protein for nuclear speckle formation ^24^, the Bromodomain-containing protein 2 (Brd2) gene, an epigenetic reader that regulates histone acetylation and chromatin structure ^25^ and Pot1b, a member of the sheltering complex required for telomere protection ^26^. Notably, protected heterochromatin domains in mouse GV stage oocytes (Figure 3 B), show a high degree of sequence alignment with recently described broad domains of H3K9me3 genomic occupancy in metaphase II oocytes ^27^, suggesting that heterochromatin domains are marked by H3K9me3 in both NSN and SN oocytes. Importantly, K-means clustering to group protected domains according to the size and height of heterochromatin domains revealed an increase in signal intensity in SN oocytes (absolute Log2 fold change=1.9) indicating that these genomic regions become less accessible and/or more heterochromatic, leading to the formation of protected heterochromatin domains with higher amplitude in a large gene cluster in SN oocytes (Figure 3 C). These results suggest a previously unrecognized developmental transition that increases the size of heterochromatin domains in SN oocytes.

We detected a total of 731 heterochromatin domains in NSN oocytes and 737 domains in SN oocytes distributed throughout all 20 mouse chromosomes, ranging in size from 150 Kb to 45.43 Mb and with a median size of 1.095 Mb. (Figure 4 A). Further analysis revealed the presence of 6 domains that were detected in SN oocytes only (Figure 4A; green dots and Suppl. Figure 1 C-D), SN-specific heterochromatin domains (green dots) map to autosomes 3,7, 17 and the X chromosome (Figure 4 B), and harbor 197 genes, including 102 protein coding genes as well as long non-coding RNAs and small nucleolar RNAs (SnoRNA). Chromosome 17 has a prominent representation of protected genes (103), including a maternally imprinted multigene cluster (IGF-2r, Acat3 and SLC22a2) as well as the histone methyl transferase Prdm9 (Figure 4 B and Suppl. Table 1), followed by the X chromosome with an abundance of (40) predicted protein coding genes, including Gm10488 and Gm10487 (mouse orthologs of human SYCP3), involved in meiotic cell cycle, DNA condensation and synaptonemal complex formation (Mouse Genome Informatics; MGI:3710522), and Gm21608, with a predicted function in germ cell development (MGI:5434963). Kegg pathway analysis revealed an enrichment for genes with functions in Tryptophan metabolism, Lysine degradation, Choline metabolism as well as Butanoate, Pyruvate metabolism and Valine degradation (Figure 4 C). These results suggest the potential heterochromatinization of a maternally imprinted gene cluster as well as critical factors required for metabolism, meiotic recombination and germ cell development during karyosphere formation in SN oocytes. No annotated genes were detected in the heterochromatin domain of chromosome 3, while protected domains of chromosome 7 harbor 26 genes including the maternal zygotic genes Nlrp4e and Nlrp5 that function in the subcortical maternal complex ^28^ in addition to abundant vomeronasal and olfactory receptor genes (Figure 4 B and Suppl. Table 1). Analysis of biological processes revealed an enrichment for genes involved in pheromone binding, protein serine/threonine kinase activity, polyamine transporter activity, basal RNA polymerase II binding and histone H3K9me and H3K36 trimethyl transferase activity (Suppl. Figure 2). These results suggest heterochromatinization of developmentally regulated genes, including olfactory receptors in SN oocytes.

**Figure 4.**
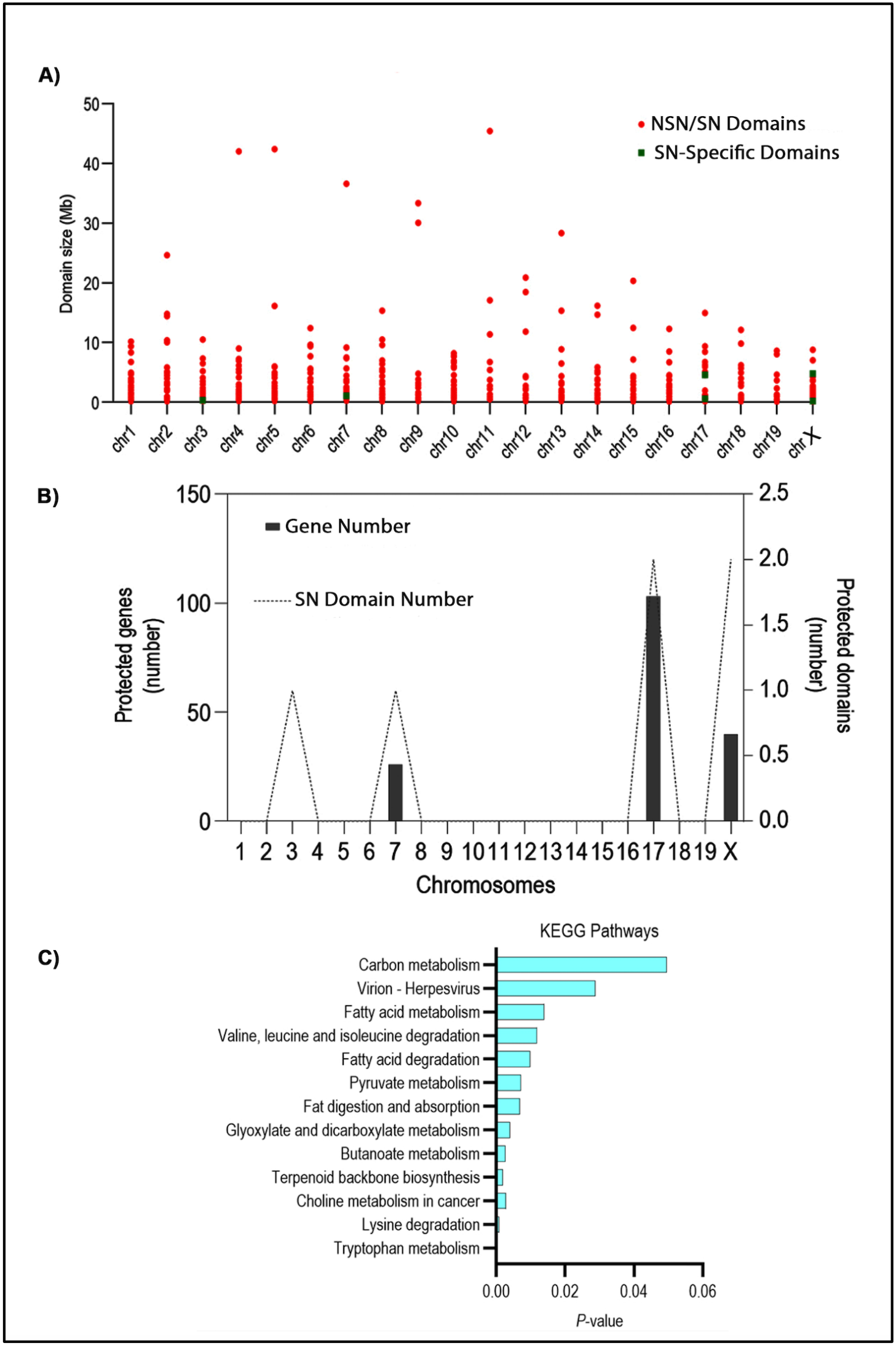
Chromosomal distribution of heterochromatin domains in NSN and SN oocytes and ontology analysis of genes harbored within SN-specific heterochromatin domains. **A)** Chromosomal localization of heterochromatin domains in NSN and SN oocytes. Heterochromatin domains that are found only in SN oocytes are shown in green. **B)** Chromosomal distribution of SN-specific heterochromatin domains and number of genes contained within each domain. **C)** Kegg pathway analysis of genes contained within SN-specific heterochromatin domains.

### Karyosphere formation promotes the formation of nucleolar associated domains (NADs) in the oocyte genome

To determine whether the higher Protect-seq signal observed in SN oocytes reflects increased association of nuclease-resistant heterochromatin with the nucleolus-like body, we systematically mapped the nuclear compartmentalization of heterochromatin domains by sequence alignment with nucleolar associated domains (NADs), using NAD finder ^14, 29^. Genome browser views indicate that many protected domains in both NSN and SN oocytes closely align with NADs (Figure 5 A; red rectangles), including a domain containing the Srrm2, Grm4, Tff3 and Brd2 genes. In addition to the domain harboring the Pot1 gene, which functions in telomere protection ^26^. We also detected the presence of NADs in SN oocytes that are absent in NSN oocytes and lack any overlap with a detectable protected heterochromatin domain (Figure 5 A; black rectangle). This SN-specific NAD (SN-NAD) harbors the Neurexin-1 gene, which is responsible for human NRX1 syndrome a developmental condition associated with autism and neurodevelopmental disorders ^30^.

**Figure 5.**
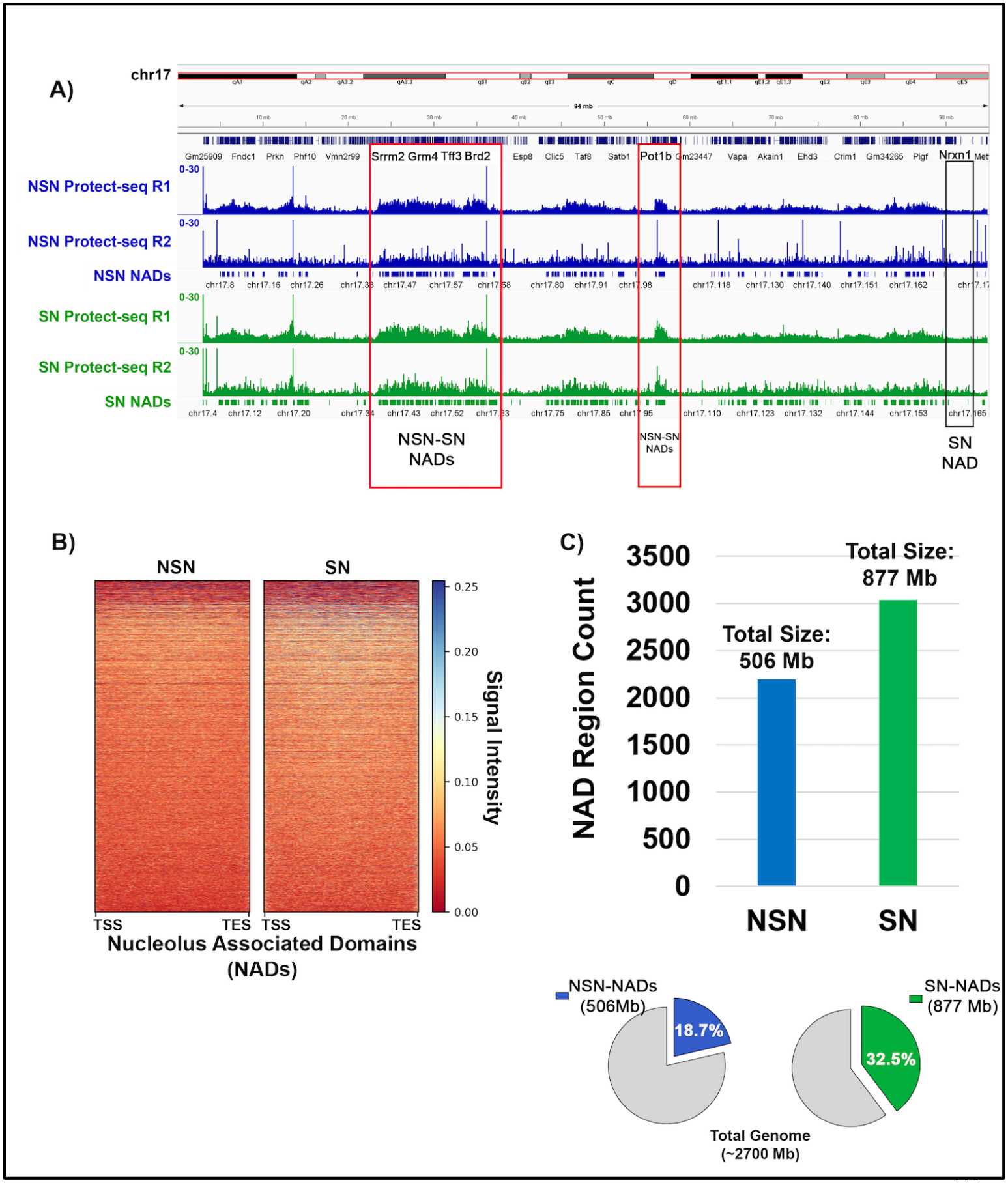
Genome-wide expansion and redistribution of nucleolus associated domains (NADs) during the NSN to SN oocyte transition. **A)** Genome-browser view of chromosome 17 showing protected heterochromatin domains in NSN oocytes (blue), closely aligned with NAD domains harboring the Srrm2, Grm4, Tff3, Brd2 and Pot1 genes in two independent experimental replicates. These protected heterochromatin domains are conserved in SN oocytes (green) and exhibit sequence alignment with NADs (red rectangles). The black rectangle shows an example of a NAD domain detected in SN oocytes that is absent in NSN oocytes. **B)** Genome-wide analysis of NADs formation in NSN and SN oocytes. The heat map illustrates a significant (P<0.05) increase in NAD signal intensity in SN oocytes. **C)** NAD region counts (Megabases; Mb) reveal a significant increase in the proportion of the genome that is associated with NADs in SN oocytes.

Notably, genome-wide analysis revealed a significant increase in signal intensity in NAD domains in SN oocytes (Figure 5 B), suggesting that formation of a peri nucleolar chromatin rim during karyosphere formation in SN oocytes may enhance the nucleolar association of heterochromatin domains and potentially contribute to the formation of NAD domains with higher amplitude during large-scale chromatin remodeling. Importantly, NAD region counts indicated a significant increase in the proportion of the genome that is comprised of NADs in NSN oocytes (506 Mb) to (877 Mb) in SN oocytes (Figure 5 C) accounting for an increase from 18.7% in NSN oocytes to 32.5% of the total genome in SN oocytes (Figure 5 C). Gene ontology analysis revealed that in NSN oocytes, NADs are enriched for terms associated with developmental genes such as epithelial tube morphogenesis, cartilage development, synapse assembly and anterior/posterior pattern specification (Figure 6A), while in SN oocytes, NADs are enriched for cell fate commitment, muscle contraction, regionalization and neuron projection guidance (Figure 6 B). These results suggest that many developmental/neuronal genes become associated with the nucleolus-like body and a transcriptionally repressive heterochromatin compartment as NAD domains during karyosphere formation in SN oocytes. Notably, several protected heterochromatin domains exhibit a dynamic regulation during developmental transitions, initially associating with NADs in the SN oocyte, showing high levels of H3K9me3 occupancy at the metaphase-II, which is maintained during the oocyte to embryo transition up to the zygote stage. However, the H3K9me3 mark is subsequently lost after the 2-cell stage, potentially reflecting changes in histone modifications and/or changes in genome compartmentalization of this NAD domain during epigenetic reprogramming in the embryo (Figure 6 C). These results indicate that histone modifications in heterochromatin domains and their association with NADs are dynamic during early embryonic development.

**Figure 6.**
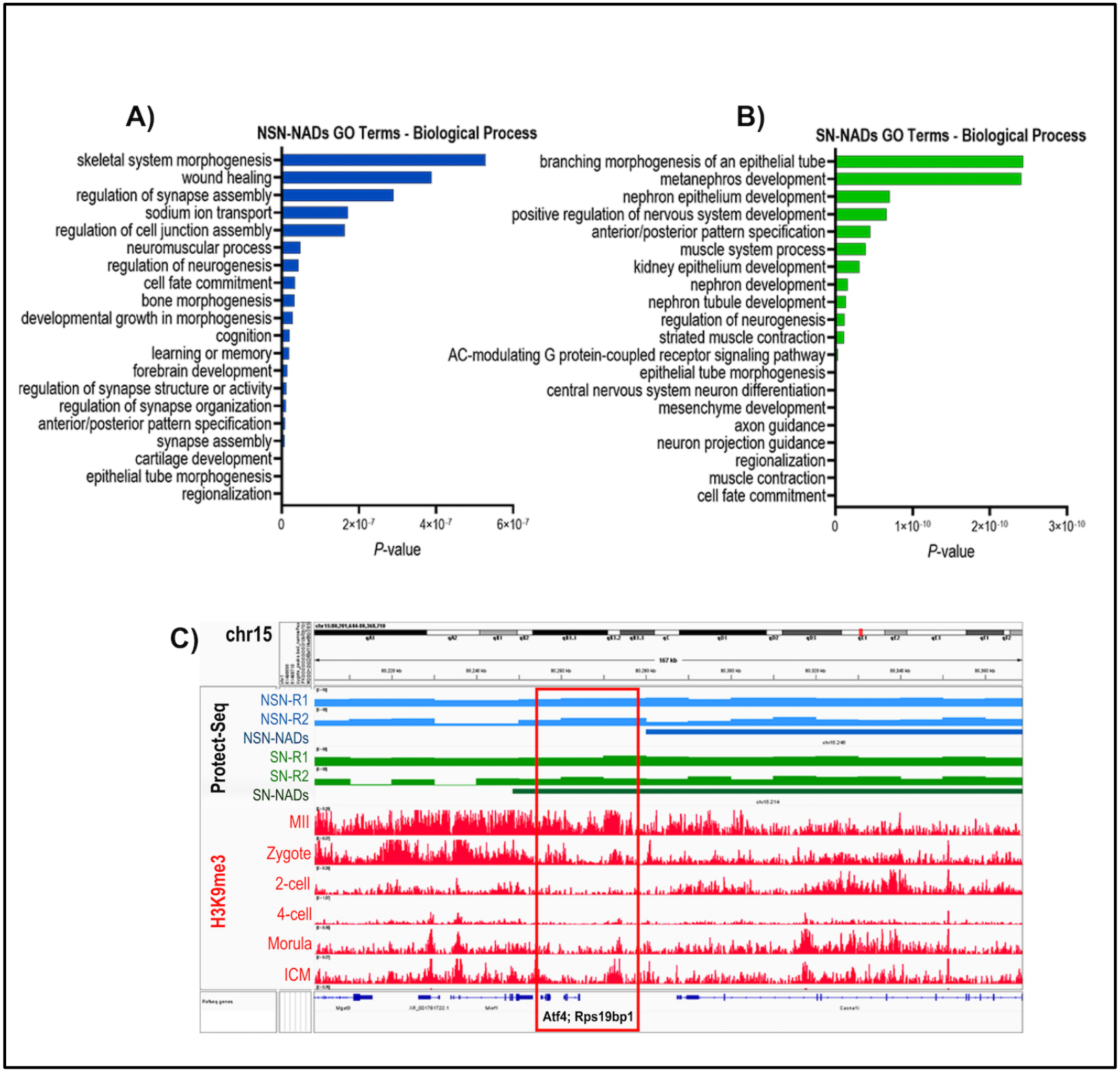
Ontology analysis of genes associated with NADs in NSN and SN oocytes. **A)** In NSN oocytes NADs harbor genes that are enriched for terms associated with developmental regulatory pathways such as epithelial tube morphogenesis, cartilage development and synapse assembly. **B)** In SN oocytes NADs are enriched for pathways related to cell fate commitment, muscle contraction, etcetera. **C)** Dynamic regulation of heterochromatin domains and their association with NADs and H3K9me3 occupancy during the oocyte-to embryo transition. Genome browser view of a representative heterochromatin domain at chromosome 15, containing the activating transcription factor (ATF4), and the ribosomal protein Rps19bp1 genes. The association of this heterochromatin domain with a NAD domain is initially detected in SN oocytes (dark green solid bar; SN NADs) but absent from NSN oocytes (red rectangle). The H3K9me3 mark is retained in the metaphase-II stage oocyte and the zygote stage embryo, but it is absent from these domains in the 2-cell and 4-cell stage and re-established at the inner cell mass (ICM) of the blastocyst stage embryo.

### Functional ablation of Lamin B1 induces loss of large-scale chromatin organization and compromises nucleolar architecture

In somatic cells, depletion of Lamin B1 and Lamin B2 induces a redistribution of constitutive and facultative heterochromatin domains ^16, 17^. However, the role of Lamin B1 in the nuclear compartmentalization of the oocyte genome remains to be established. To investigate the effects of Lamin B1 depletion on chromatin structure in GV stage oocytes, we induced an acute TRIM21-mediated proteasomal degradation of Lamin B1 protein using the ubiquitin ligase and Fc receptor TRIM21 ^19^. To this end, SN oocytes were sequentially microinjected first with Trim21-encoding capped mRNAs and incubated overnight to allow for TRIM21 protein expression followed by microinjection with specific antibodies against Lamin B1 (Figure 7 A). Non-injected and mock injected (Trim21 capped mRNA or Lamin B1 antibody only) oocytes served as experimental controls. Oocytes were cultured for 8 h prior to fixation and immuno fluorescence analysis for Lamin B1 (red) and chromatin counterstaining with YO-PRO^TM^-1 (green) and DAPI (blue). As expected, Lamin B1 fluorescent labeling was observed at the nuclear membrane (arrow) in both non-injected and mock injected control groups (Figure 7 B). In contrast, Lamin B1 protein was significantly reduced or undetectable in 77.1 % of Trim21/Lamin B1 injected oocytes, reflecting efficient Lamin B1 depletion (Figure 7 B-C). Importantly, depletion of Lamin B1 induced striking changes in large-scale chromatin organization and nucleolar morphology in a significant proportion (72.4%) of oocytes (Figure 7 B-C, Suppl. Movies 7-9), in which chromatin appeared collapsed around an abnormal nucleolus-like body in the majority of oocytes. Laser scanning confocal microscopy and analysis of 3-D renderings using IMARIS revealed a significant loss of large-scale chromatin organization and the formation of a highly compact chromatin cluster in Lamin B1 depleted oocytes compared to controls. Importantly, a similar response was also observed in NSN oocytes following acute depletion of Lamin B1 (Figure 7 D). These results indicate that Lamin B1 function is required for maintenance of large-scale chromatin structure and nucleolar integrity in both NSN and SN oocytes.

**Figure 7.**
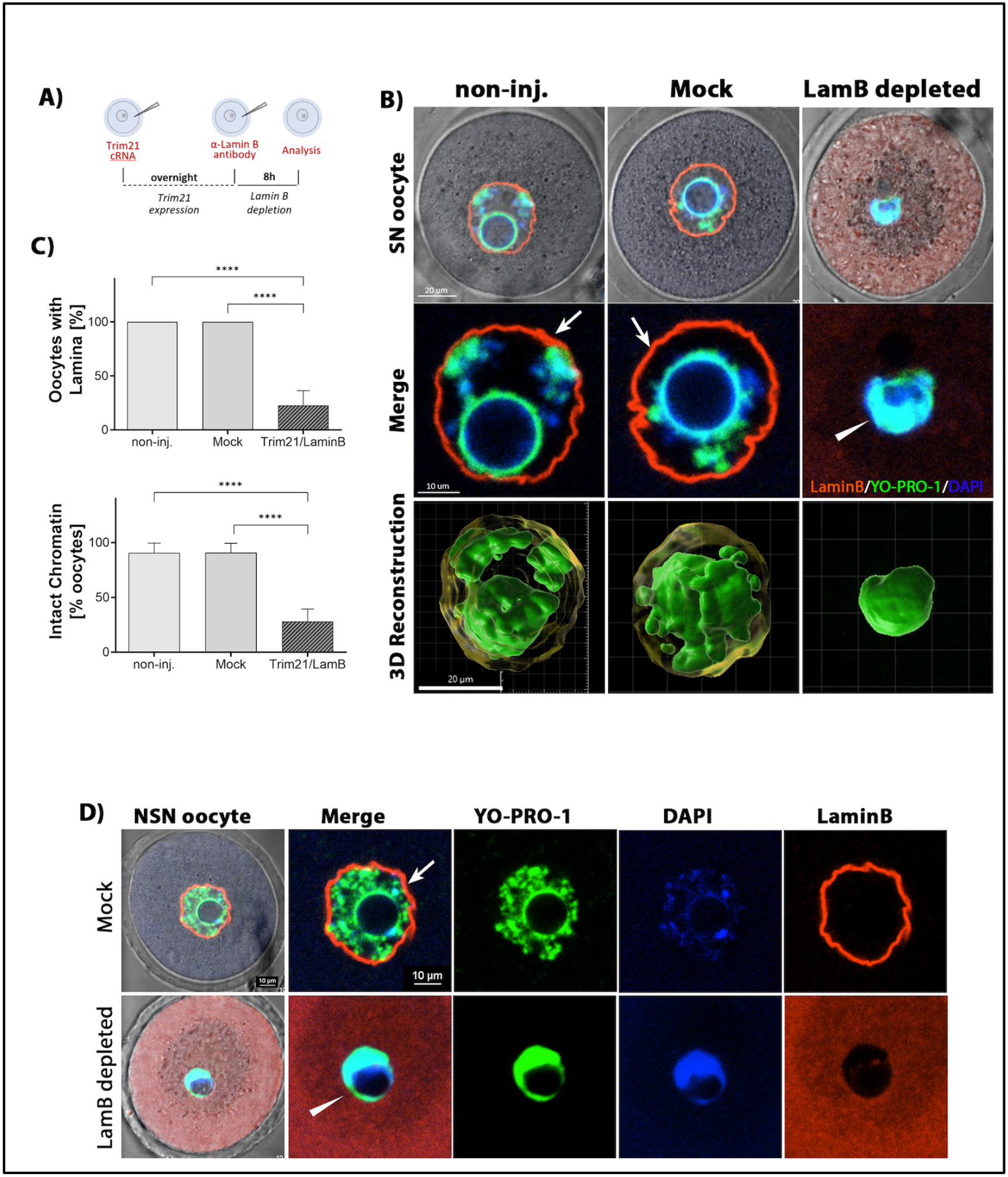
Functional ablation of Lamin B1 induces loss of large-scale chromatin organization. **A)** Experimental design for acute depletion of Lamin B1 using TRIM21-mediated proteasomal degradation in SN oocytes. **B)** Laser scanning confocal microscopy of control non-injected, mock-injected or Lamin B1 depleted oocytes. Lamin B1 at the nuclear membrane (red) is present in control and mock-injected oocytes. Note the loss of the nuclear membrane and the resulting chromatin compaction (green) in Lamin B1 depleted oocytes. 3-D reconstruction using IMARIS confirms the formation of a highly compact chromatin structure in Lamin B1 depleted oocytes. **C)** Acute Lamin B1 depletion induced a significant (P<0.05) reduction in the proportion of oocytes that exhibited and intact nuclear membrane as well as intact chromatin organization. Data presented as the mean ± S.D. of three independent experimental replicates. **D)** A similar response was observed after acute depletion of Lamin B1 protein expression in NSN oocytes.

Chromatin compartmentalization into euchromatic and heterochromatic domains is of outmost importance for cellular function ^20, 31^. Thus, we determined the effect of changes in large-scale chromatin structure on chromocenter organization in Lamin B1 depleted oocytes. Changes in chromatin compaction in control and Lamin B1 depleted oocytes were compared using value-ranked nuclear fluorescence intensity measurements ^32^, with brighter color indices indicating higher degrees of compaction (Figure 8 A, B). As expected, the color index and hence the level of chromatin compaction were higher at chromocenters and the nucleolar rim in both control groups. However, Lamin B1 depleted oocytes exhibited extreme chromatin compaction resulting in the formation of a DNA cluster exhibiting homogenous and extremely bright DAPI staining. Notably, chromocenters were no longer detectable under confocal microscopy (Figure 8A). To quantify changes in large-scale chromatin organization, we measured the heterogeneity of DAPI-DNA staining of each nucleus as a coefficient of variation (DAPI-CV), a robust method to quantify changes in chromatin compaction in mammalian cells ^33^. Quantitative analyses of DAPI fluorescence intensity revealed that chromatin compaction significantly (P<0.05) increased in Lamin B1-depleted oocytes compared to control samples (Figure 8 B), resulting in a significantly lower (P<0.01) DAPI coefficient of variation compared to control oocytes due to the homogeneous, bright DNA staining of highly condensed chromatin in Lamin B1 depleted oocytes (Figure 8 C). Super-resolution structural illumination (SR-SIM) analysis of DAPI stained control oocytes clearly resolves globular chromocenters (arrows) and the peri nucleolar rim (Figure 8 D) as well as less condensed euchromatin fibers (Figure 8 D; arrowheads). However, chromocenters are no longer discernible in Lamin B1 depleted oocytes illustrating dramatic differences in chromatin compaction (Figure 8 D). These results provide evidence that Lamin B1 plays a critical role in the regulation of large-scale chromatin organization and is required to maintain the unique nuclear architecture of GV stage oocytes.

**Figure 8.**
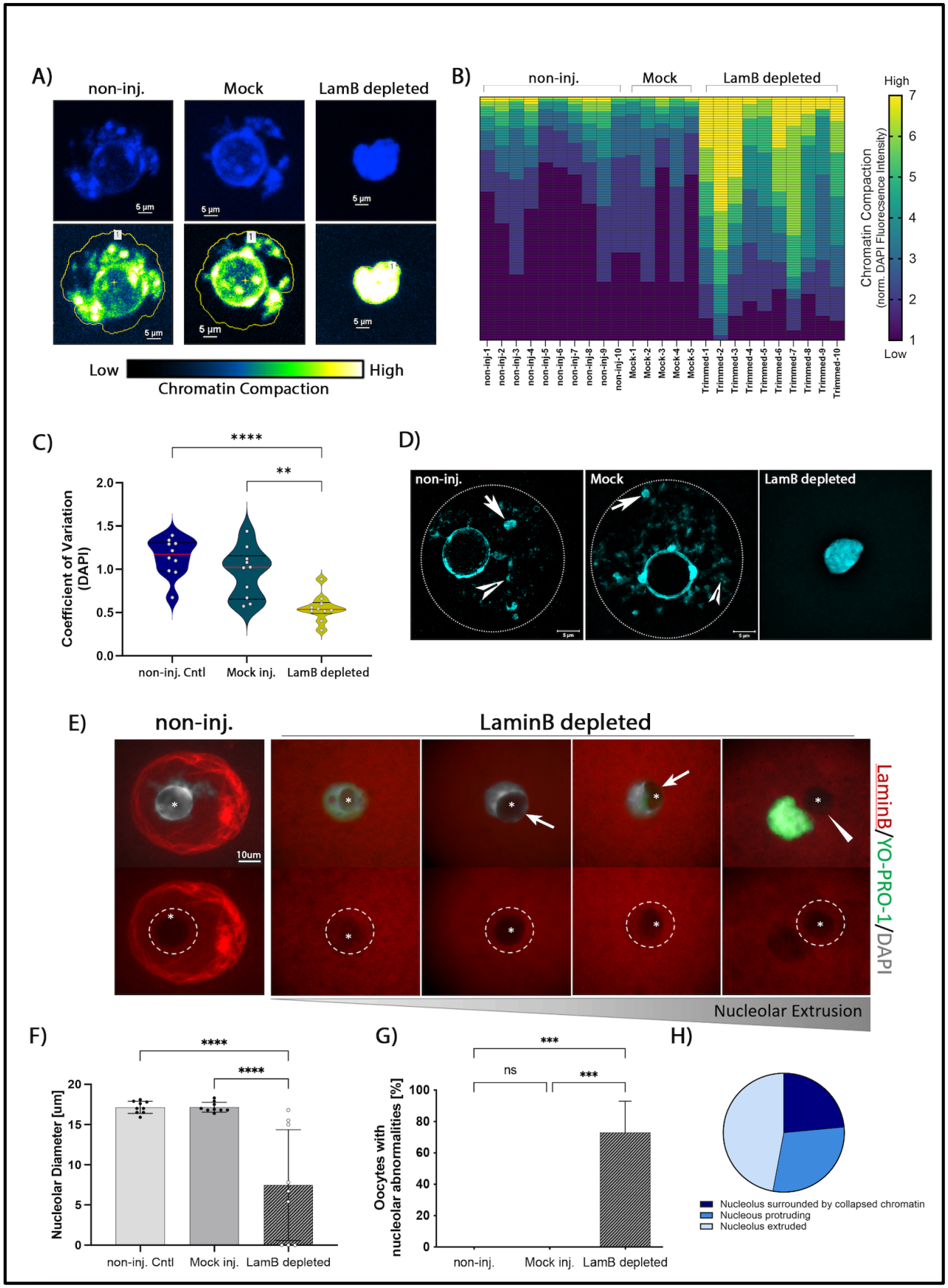
Loss of Lamin B1 function induces chromatin compaction disrupting nucleolar integrity and chromatin-nucleolar interactions. **A)** Changes in chromatin compaction in Lamin B1 depleted oocytes. Control and mock-injected oocytes exhibit bright, DAPI stained, globular chromocenters attached to the nucleolus. However, loss of Lamin B1 function disrupts large-scale chromatin structure and results in the formation of a highly compact chromatin cluster in which chromocenters are no longer detected under confocal microscopy. **B)**Quantification of the extent of chromatin compaction as determined by DAPI fluorescence intensity. A significant increase in the extent of chromatin compaction in Lamin B1 depleted oocytes results in enhanced DAPI fluorescence intensity (yellow bars). **C)** The presence of chromocenters in control and mock-injected oocytes results in a similar DAPI coefficient of variation. Loss of Lamin B1 function results in a significant (P<0.05) decrease in the DAPI coefficient of variation due to the extent of chromatin compaction in which chromocenters are no longer detectable under confocal microscopy. Data are presented as the mean, min, max as well as the 25^th^ and 75^th^ percentile of (n=10) oocytes per group. **D)** Super-resolution chromatin analysis using structural illumination (SR-SIM) clearly distinguishes globular chromocenters (arrows) as well as chromatin fibers (arrowheads) in control and mock-injected oocytes. However, chromatin compaction in Lamin B1 depleted oocytes disrupts the large-scale organization of nuclear domains. **E)** Chromatin compaction in Lamin B1 oocytes is associated with a peripheral displacement (arrows) of the nucleolus-like body (*) leading to nucleolar extrusion in which, the chromatin cluster is no longer in contact with the nucleolus-like body (arrowhead). **F)** Lamin B1 depleted oocytes exhibit a significant (P<0.001) reduction in nucleolar diameter. **G-H)** Loss of Lamin B1 function induced a significant (P<0.001) increase in nucleolar abnormalities.

The nucleolus plays an important role as an anchoring site for heterochromatin formation, transcriptional silencing and is critical for the regulation of chromatin plasticity during ES differentiation ^34, 35^. Notably, our results indicate that loss of Lamin B1 in GV stage oocytes also has striking effects on nucleolar integrity. For instance, chromatin compaction induced a decrease (P<0.001) in the average nucleolar diameter in Lamin B1 depleted oocytes (Figure 8 E-F) and dramatically increased (P<0.005) the proportion of oocytes with nucleolar abnormalities, including formation of small nucleoli, either enclosed by, or only peripherally associated with collapsed chromatin (Figure 8 E; arrows), as well as nucleoli that had been completely detached (arrowhead) from a compact chromatin cluster (Figure 8 E-H). These results provide the initial evidence indicating that loss of Lamin B1 function compromises nucleolar integrity and chromatin-nucleolar interactions in the GV stage oocyte.

### Partial recovery of Lamin B1 expression induces chromatin reorganization and large-scale remodeling of chromocenters around the nucleolus-like body

Efficient protein depletion requires that the levels of TRIM21 exceed that of the target protein to ensure its functional ablation. However, the efficiency of protein degradation decreases over time due to limiting levels of TRIM21 ^19^. Thus, we determined whether expression of Lamin B1 was restored following extended culture (>10 hours) of microinjected oocytes at the GV stage. Faint Lamin B1 staining was detected at the nuclear lamina in 19% of oocytes after >10 hours following the initial microinjection of Lamin B1 antibody and TRIM21, suggesting a partial recovery of Lamin B1 expression (Figure 9 A). Moreover, we detected a significant (P<0.001) increase in the proportion (32.8%) of recovered oocytes that exhibited membrane blebbing, chromatin fragments or micronuclei, indicative of genome instability (Figure 9 A-B, Suppl. Movie 10). Analysis of nuclear lamina components, Lamin B (green) and Lamin A/C (red) (Suppl. Figure 3 A), revealed striking differences in structural integrity following partial recovery from Lamin B1 depletion as indicated by a significant (P<0.05) decrease in both the number of edges and the number of branchpoints per edge, leading to the formation of a sparse and patchy nuclear membrane meshwork of both Lamin A/C and Lamin B isoforms (Suppl. Figure 3 A-B). These data indicate that although Lamin B1 is partially re-expressed in a portion of recovered oocytes, the nuclear lamina exhibits severe defects in both Lamin A/C and Lamin B1 meshwork integrity, suggesting that Lamin B1 function is required for nuclear membrane integrity at the germinal vesicle stage.

**Figure 9.**
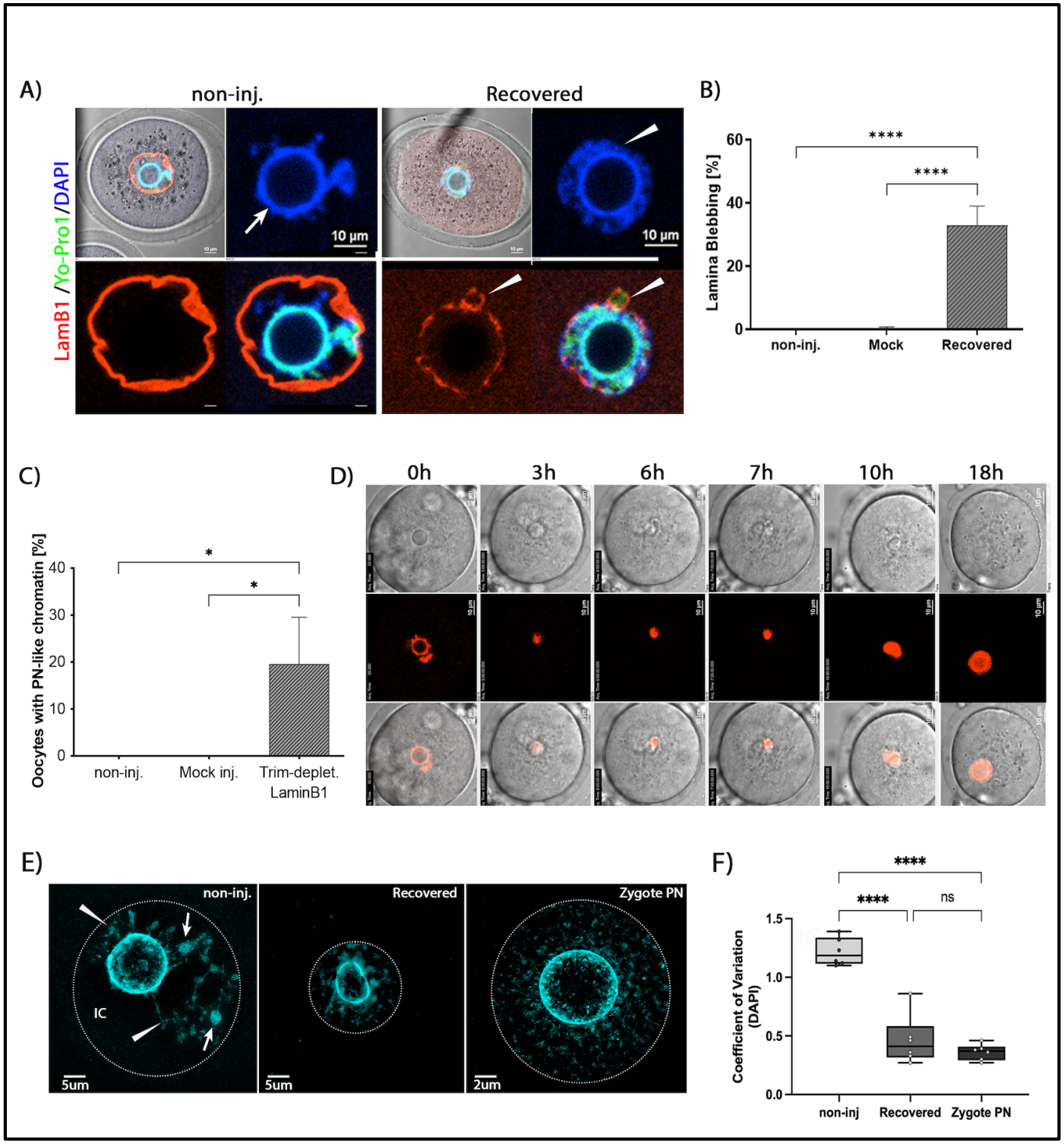
Partial recovery of Lamin B1 expression is associated with abnormal large-scale chromatin reorganization and signs of chromosome instability. **A)** Laser scanning Confocal microscopy showing partial recovery of Lamin B1 expression (red) after long term culture (>10h) of microinjected oocytes. Chromatin becomes reorganized into an atypical nucleus, resembling the pronucleus (PN-like) configuration typical of the zygote stage embryo. Note the absence of globular chromocenters and the formation of nuclear blebbing (arrowheads). **B)** Oocytes with partially recovered Lamin B1 expression exhibit a significant (p<0.001) increase in nuclear lamina blebbing. **C)** Percentage of recovered oocytes showing a PN-like chromatin configuration. Data presented as the mean± S.D. of three independent experimental replicates. **D)** Live cell imaging showing the different stages of large-scale chromatin remodeling following Lamin B1 depletion (3-8h) and recovery (10-18h). **E)** Super-resolution structural illumination in control oocytes showing globular chromocenters (arrows), chromatin fibers (arrowheads) and the inter-chromatin (IC) space compartment. In contrast, recovered oocytes show a premature PN-like configuration in which chromocenters become reorganized into a laminar structure that completely surrounds the nucleolus, a configuration characteristic of the nucleolus precursor body of the zygote-stage embryo. Note the absence of globular chromocenters in the nucleoplasm in both recovered microinjected oocytes and a zygote stage pronucleus (PN). **F)** Consistent with the loss of globular chromocenters from the nucleoplasm both, oocytes which recovered Lamin B1 expression, as well as control zygote-stage pronuclei show a significant (P<0.001) decrease in DAPI coefficient of variation compared with control, non-injected GV stage oocytes that exhibit globular chromocenters. Boxplots indicate the mean, min, max as well as the 25^th^ and 75^th^ percentile of (n=5) oocytes per group.

Notably, partial recovery of Lamin B1 expression was associated with the formation of small nuclei with a diffuse chromatin configuration around a prominent nucleolar rim (Figure 9 A, C). Live cell imaging of Lamin B1 trimmed oocytes expressing a recombinant histone H2B-RFP revealed that chromatin initial compaction is already evident by 3 h following microinjection of the Lamin B1 antibody, while detachment of chromatin from the nucleolus is detected by 6-7 hours followed by partial recovery of chromatin organization by 10-18 hours. Notably, in these oocytes, chromatin becomes reorganized around a centrally located nucleolus, forming a peri nucleolar rim and with decondensed chromatin evenly distributed throughout the entire nucleoplasm (Figure 9 C, D, Suppl. Movie 9). These findings suggest that depletion of exogenous Lamin B1 antibody and/or reduced levels of Trim21 expression can exert rate-limiting effects on Lamin B1 depletion, leading to partial recovery of Lamin B1 protein expression during long term culture of GV stage oocytes. Importantly, these results also reveal that the partial recovery of Lamin B1 is associated with an atypical large-scale chromatin reorganization around the nucleolus as well as with signs of chromosome instability such as nuclear blebbing.

Next, we conducted a super resolution analysis using structural illumination to investigate the extent of chromatin reorganization in oocytes with recovered Lamin B1 expression compared to non-injected oocytes (Figure 9 E). Consistent with our previous results (Figure 1 A), in control, non-injected oocytes the nucleolus exhibits a polar localization towards the nuclear membrane and is bound by globular chromocenters, while the nucleus contains a prominent interchromatin space (IC) as well as a network of chromatin fibers (arrowheads) and globular chromocenters (arrows). In contrast, oocytes with partially recovered Lamin B1 expression exhibit a small nucleus with chromatin fibers uniformly distributed throughout the nucleoplasm occupying the entire germinal vesicle.

Notably, upon large-scale chromatin reorganization in recovered oocytes, DAPI-bright chromocenters are no longer detected in the nucleoplasm and instead, acquire a laminar configuration forming a complete ring around the nucleolus-like body at the germinal vesicle stage, a structure closely resembling chromocenter organization around the nucleolus precursor body of the zygote stage embryo (Figure 9 E). Consistent with the absence of chromocenters from the nucleoplasm in recovered oocytes, we detected a significant (p<0.001) reduction in the DAPI coefficient of variation compared with non-injected controls, but similar to the zygote stage pronucleus, which lacks globular chromocenters in the nucleoplasm (Figure 9 F). These results suggest that the partial recovery of Lamin B1 levels is insufficient to restore the oocyte’s canonical large-scale chromatin organization. Importantly, our results suggest that loss of Lamin B1 function is associated with large-scale remodeling of chromocenters around the nucleolus upon chromatin reorganization in recovered oocytes.

### Acute Lamin B1 depletion impairs genome stability during meiotic maturation

To determine whether Lamin B1 depletion affects the oocytes’ capacity to resume meiosis and mature to the metaphase-II stage (M-II), oocytes were subjected to acute Lamin B1 depletion as described above and incubated for 8 h. The oocytes were subsequently allowed to mature *in vitro* for 18h (Figure 10 A). Immunochemical analysis of oocytes with acetylated alpha-tubulin (green) revealed that Lamin B1 depletion did not adversely affect meiotic maturation as indicated by similar MII rates (Figure 10 B-C).

**Figure 10.**
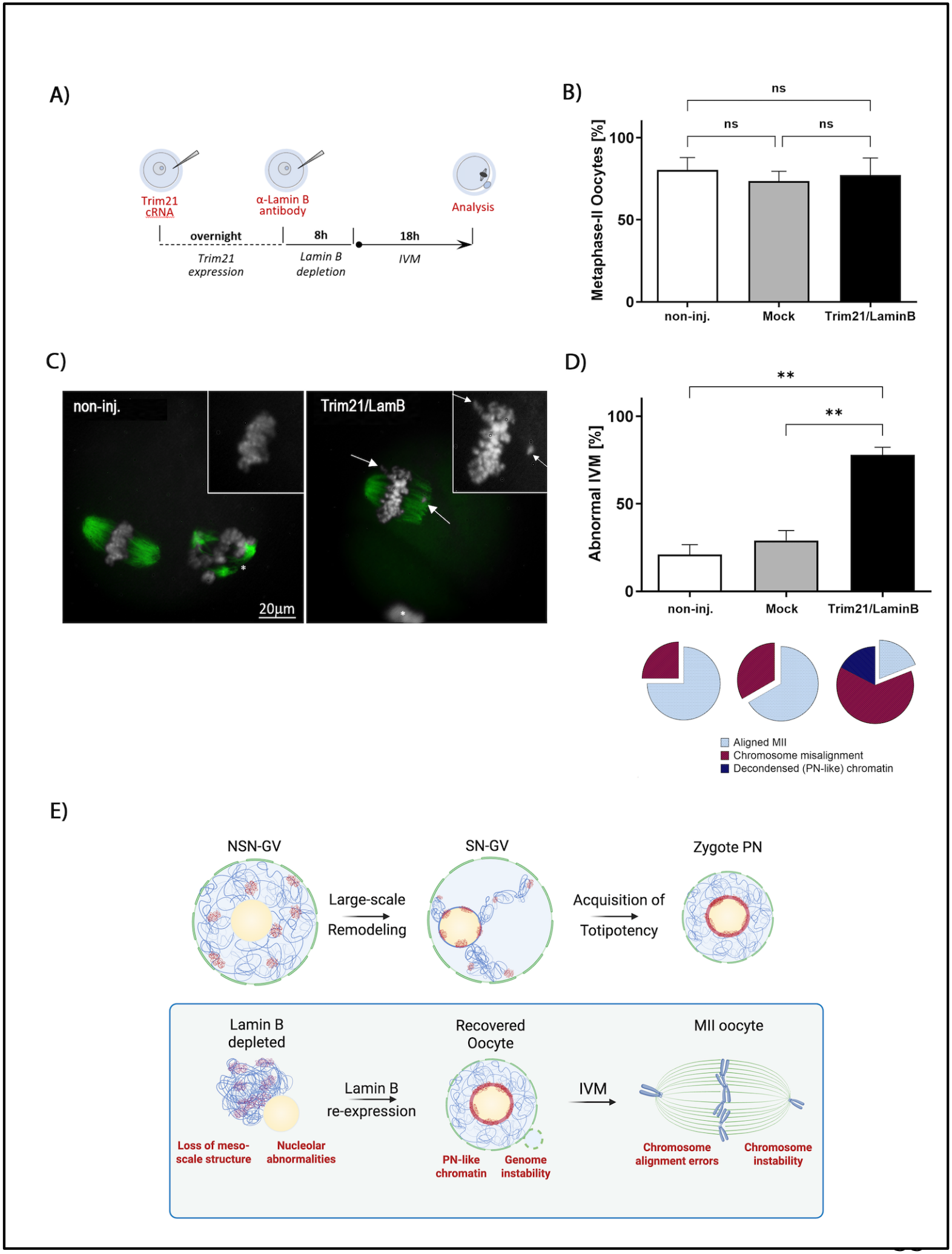
Acute Lamin B1 depletion induces abnormal chromosome alignment with the meiotic spindle. **A)** Experimental design for Lamin B1 depletion and oocyte in vitro maturation. **B)** Loss of Lamin B1 function has no significant effect on the rates of meiotic maturation to the metaphase-II stage. **C-D)** Lamin B1 depleted oocytes exhibit a significant (P<0.05) increase in the proportion of oocytes that exhibit chromosome misalignment and abnormal chromosome structure. Data presented as the mean ± S.D. of three independent experimental replicates. **E)** A working model for the large-scale chromatin remodeling events following partial recovery of Lamin B1 expression and potential consequences for chromosome instability.

However, a striking proportion (74.5%; P<0.01) of Lamin B1 depleted oocytes exhibited chromosome misalignment at the MII spindle (arrows) as well as abnormal chromatin configuration and genome instability (Figure 10 C, D). These results indicate that changes in large-scale chromatin organization in response to Lamin B depletion are incompatible with accurate chromosome segregation during meiotic resumption. Moreover, it provides novel evidence for a critical role of the nuclear lamina in chromatin organization in pre-ovulatory oocytes, with important implications for genome stability during meiotic maturation. A working model for the large-scale reorganization of chromocenters following Lamin B1 depletion is illustrated in (Figure 10 E). Depletion of Lamin B1 at the germinal vesicle stage leads to loss of large-scale chromatin structure and the formation of a highly compact chromatin cluster that induces nucleolar abnormalities and its eventual detachment from the nucleolus. Partial recovery of Lamin B1 expression is associated with the large-scale remodeling of chromocenters into a pronucleus (PN-like) configuration, a structure that is incompatible with proper chromosome segregation leading to severe chromosome instability in the oocyte.

## Discussion

Heterochromatin formation is a major driver of genome compartmentalization and is essential for maintenance of genome stability ^13^. Mammalian oocytes undergo striking changes in large-scale chromatin organization in preparation for meiosis onset. This is a critical developmental transition that is strictly required for accurate chromosome segregation as well as the acquisition of both, meiotic and developmental potential ^9-11^. However, whether large-scale chromatin remodeling affects the formation of heterochromatin domains and the unique spatial organization of the oocyte genome remained to be established. Here, we conducted a genome-wide analysis of heterochromatin domains in pre-ovulatory mouse oocytes in combination with acute, Trim 21-dependent proteasomal degradation of Lamin B1 to determine the potential role (s) of karyosphere formation and the nuclear lamina on genome organization. Our results provide evidence that large-scale chromatin remodeling during karyosphere formation enhances the nucleolar association of heterochromatin domains. In turn, the spatial re-organization of transcriptionally repressive heterochromatin domains promotes the formation of nucleolar associated domains (NADs) and potentially contributes to enforce the localization of critical maternally imprinted loci as well as metabolic, developmental and neuronal genes within a transcriptionally repressive nucleolar heterochromatin compartment in the mammalian oocyte genome. Functional ablation of Lamin B1 disrupts large-scale chromatin organization and nucleolar integrity in mouse oocytes. Notably, upon partial recovery of Lamin B1 expression, chromatin becomes reorganized around the oocyte’s nucleolus-like body. However, chromocenters undergo striking large-scale chromatin remodeling and acquire a ring-like configuration, similar to that observed in the nucleolus-precursor bodies of zygote stage pronuclei, a configuration that is incompatible with accurate chromosome segregation during meiotic resumption. These results indicate that Lamin B1 function regulates large-scale chromatin organization and nucleolar integrity in mouse oocytes and suggest the intriguing possibility that developmentally regulated Lamin B1 degradation during germinal vesicle breakdown and global chromatin condensation during meiotic resumption may contribute to the large-scale remodeling of chromocenters into a pronuclear-type configuration in the zygote stage embryo.

The mechanisms regulating global chromatin structure in preparation for meiosis onset in mammalian oocytes are not fully understood. Here, we conducted a three-dimensional analysis of large-scale chromatin organization and chromatin-nuclear envelope interactions in live oocytes, allowing for the first time, to directly compare changes in centromeric heterochromatin (chromocenter) mobility as well as the dynamics of chromatin-nuclear lamina contacts between NSN and SN oocytes within the intact nuclear environment. Our results indicate that large-scale chromatin remodeling into the SN configuration leads to a significant reduction in chromatin volume as well as reduced chromatin-nuclear lamina interactions. Moreover, the subsequent increase in nuclear envelope dynamics is associated with increased chromocenter mobility in SN oocytes. We have recently demonstrated that transcriptionally inactive SN oocytes exhibit remarkably mobile chromocenters ^4^.

However, the mechanisms regulating enhanced chromocenter mobility (speed and path length) in SN oocytes remained to be determined. Previous studies in drosophila embryos and mouse oocytes indicate that microtubule-induced nuclear envelope fluctuations have a direct impact on chromatin motion ^36, 37^. Our comparison of chromatin and nuclear envelope dynamics between NSN oocytes and SN oocytes suggest that chromatin condensation around the nucleolus results in the loss of chromatin-nuclear lamina interactions, inducing the formation of a large interchromatin space. Thus, reducing the constraints imposed by chromatin tethering to the nuclear lamina, together with enhanced nuclear envelope dynamics contribute to higher chromocenter mobility in SN oocytes.

Importantly, and consistent with our previous studies on super-resolution analysis of chromocenter organization ^4^, live cell centromere tracking using a TALE-satellite DNA probe provided additional evidence indicating that chromocenters that physically associate with the nucleolus-like body remain as clearly defined globular heterochromatin domains. Our results suggest that the peri nucleolar heterochromatin rim detected following karyosphere formation in SN oocytes corresponds to histone H2B-labeled genomic DNA sequences that become highly resistant to nuclease digestion, potentially representing a previously unrecognized example of facultative heterochromatin formation in the oocyte genome. In somatic and embryonic stem cells, heterochromatin domains are essential for 3-D genome organization and silencing of developmentally regulated genes ^14, 15^. However, little is known regarding the underlying mechanisms of heterochromatin formation in the oocyte genome. Our results provide the first genome-wide analysis of heterochromatin domains during a critical period of large-scale chromatin remodeling and transcriptional silencing in preparation for meiosis onset. Protected (nuclease resistant) heterochromatin domains are highly conserved between NSN and SN oocytes, exhibit a median size of

1.095 megabases and are enriched with broad domains of H3K9me3 occupancy. Notably, SN oocytes exhibit a 3.74-fold increase in signal intensity suggesting the formation of wider and less accessible protected heterochromatin domains of higher amplitude, providing additional evidence for a process of heterochromatin formation during karyosphere formation. Mammalian oocytes of multiple species undergo global transcriptional silencing during the transition into the SN configuration ^11^. Importantly, recent studies indicate that the size and formation of functionally distinct heterochromatin domains including lamina-associated domains (LADs) is determined by transcriptional activity ^23^. Elegant super-resolution (STORM), and single molecule tracking studies indicate that absence of transcription leads to the formation of larger heterochromatin domains, a mechanism that is conserved amongst multiple somatic cell lines ^23^. However, identification of lamina-associated domains in the Kant et al., study was based solely on microscopic proximity to the nuclear periphery and pharmacological inhibition of transcription with Actinomycin D. Our current studies provide evidence on a genome-wide basis using a natural, developmentally regulated global transcriptional repression event during the SN transition in mammalian oocytes and suggest a unique contribution of the oocyte’s nucleolus-like body in the spatial organization of heterochromatin domains during karyosphere formation.

We detected 731 broad heterochromatin domains in NSN oocytes and 737 broad domains in SN oocytes distributed throughout all 20 mouse chromosomes. Previous studies using Protect-seq have described an average of 456 heterochromatin domains present in HCT-116 cells, ranging in size from 350 Kb in HT1080 cells to 1.1 Mb in HCT-116 cells, suggesting that the number and size distribution of heterochromatin domains is cell-type specific and that their nuclear compartmentalization may change during cell differentiation ^15, 18, 38^. Mammalian oocytes exhibit an atypical genome organization, with large chromocenters and prominent heterochromatin accumulation unique to karyosphere formation around the nucleolus ^4, 11^. The nucleolus is known to regulate heterochromatin formation ^39^, thus, the higher number of heterochromatin domains detected in the oocyte genome may reflect the formation of a prominent transcriptionally repressive nuclear compartment around the unique nucleolus-like body. Heterochromatin domains in NSN and SN oocytes show a high degree of sequence alignment with nucleolus associated domains (NADs). Notably, SN oocytes exhibit an increase in the proportion of the genome (32.5%) that is detected as NADs suggesting that large-scale chromatin remodeling into the SN configuration induces changes in the nuclear compartmentalization and spatial re-organization of heterochromatin domains towards peri nucleolar heterochromatin in preparation for meiotic onset. Our results indicate a 13.8% increase in the size of NADs in transcriptionally inactive SN oocytes. Interestingly, treatment of somatic cells with Actinomycin D resulted in a 20.2% increase in heterochromatin domain size, leading to larger chromatin packing domains after transcriptional repression ^23^.

The functional significance of a heterochromatin domain harboring the Igf2r, Acat3 and Slc22a2 imprinted gene cluster in the oocyte genome remains to be established. However, previous studies indicate that chromatin changes established in the gametes provide an important epigenetic mark that confers replication asynchrony between parental alleles of imprinted genes in the early embryo, albeit through an unknown mechanism ^40, 41^. In somatic cells, nucleolus associated domains (NADs) exhibit extensive overlap with lamina associated domains (LADs), which, in turn are known to overlap with late DNA replication domains ^14, 18^, thus the heterochromatin domain containing Igf2r in the oocyte genome may contribute to enforce the late replication status of the maternal Igf2r allele detected in the zygote stage embryo ^41^. In support of this notion, previous studies indicate the presence of a 1 Mb domain around the Igf2r locus associated with late DNA replication of the maternal allele in the zygote stage embryo that shows early replication in the paternal allele ^41^. Thus, formation of a heterochromatin domain at the Igf2r gene cluster in the oocyte may be part of the long sought cis-acting molecular mechanism(s) conferring replication asynchrony of imprinted genes in the early embryo. In addition to the Igf2r imprinted gene cluster, we detected heterochromatin domains harboring genes enriched for metabolic functions (Acat2/Acat3), meiotic recombination (Prdm9) and germ cell development (SYCP3) suggesting a process of heterochromatinization of developmentally regulated genes in SN oocytes. In somatic cells, the nucleolar periphery is known to be a major heterochromatin docking site that functions as a silencing hub to regulate the transcriptional quiescence of developmentally regulated genes ^14, 29^. Consistent with this function, many developmentally regulated genes including olfactory receptors and neural development genes on chromosome 7, become associated with the nucleolus-like body as NADs during karyosphere formation in SN oocytes. Vomeronasal and olfactory receptor genes on chromosome 7, as well as the activating transcription factor (Atf4) on chromosome 15, associate with NADs in mouse embryonic stem (ES) cells, where NADs are known to act as a silencing compartment for neural genes ^29^. The activating transcription factor (Atf4) functions in the integrated stress response, regulates amino acid metabolism and redox homeostasis and can directly activate the ribosomal protein S19 binding factor (Rps19bp1) in hematopoietic cells ^42^. Rps19bp1 is also known as AROS (Active regulator of SIRT1) and is a nucleolar chaperone essential for ribosome biogenesis, the regulation of the cellular stress response and a direct target of Atf4 ^42^. Importantly, our results indicate that the levels of H3K9me3 occupancy at a specific heterochromatin domain harboring the Atf4 and Rps19bp1 genes and its association with NADs is dynamic during the oocyte to embryo transition, potentially reflecting changes in histone modifications and/or genome compartmentalization during epigenetic reprograming in the pre-implantation embryo.

B-type Lamins are constitutively expressed throughout development, and Lamin B1 plays a major role in the regulation of chromatin-nuclear lamina interactions ^16, 17^. Acute depletion of Lamin B1 and Lamin B2 in HCT116 cells using the Auxin-degron system ^16^ or a CRISPR-Knockout of Lamin B1 in a breast cancer cell line ^20^, induced significant changes in chromatin domain organization, gene expression and enhanced chromatin mobility without affecting nuclear integrity. Notably, Lamin B1 and Lamin B2 depletion redistribute both facultative and constitutive heterochromatin domains including lamina associated domains without significantly changing higher-order chromatin folding or genome topology ^16, 20^. In contrast, acute Lamin B1 depletion in oocytes results in a striking increase in large-scale chromatin compaction, changes in nucleolar morphology and loss of chromocenter organization. Thus, Lamin B1 function is required for global chromatin organization, nucleolar integrity and maintenance of the unique nuclear architecture present in both NSN and SN oocytes. Although, acute depletion of Lamin B1 function in somatic cells does not induce major changes in global nuclear architecture, reduced activity of the nuclear pore proteins NPP-19 and NPP-8 following RNAi causes severe defects in nuclear morphology and abnormal chromatin condensation in the C. *elegans* embryo ^43^, consistent with a prominent role of the nuclear lamina in the regulation of nuclear architecture in the germ line and early embryo. Abnormally shaped nuclei were also detected in 39% of mouse embryonic fibroblasts carrying an insertional mutation of Lamin B1 ^17^ as well as in HCT116 cells following 24 and 72 hours of Auxin-dependent degradation of Lamin B1 ^16, 44^, suggesting a critical role for Lamin B1 in maintenance of nuclear structure and large-scale chromatin organization. Importantly, our super resolution and live cell imaging studies indicate that acute Lamin B1 depletion severely disrupts chromatin interactions with the nucleolus-like body. In addition to a significant reduction in nucleolar diameter, a high proportion of Lamin B1 depleted oocytes exhibit a small nucleolus-like body, which was frequently displaced towards a peripheral localization or completely detached from a compact chromatin cluster, resulting in the loss of chromatin-nucleolar interactions in the GV stage oocyte. Previous studies indicate that functional ablation of Lamin B1 in HeLa cells induces complex structural changes, including the fusion of an abnormally elongated nucleolus with the nuclear periphery. Moreover, these changes were found to be reversible suggesting that Lamin B1 is required to regulate the architecture and functional plasticity of the nucleolus ^45^. Notably, in our study, partial recovery of Lamin B1 expression was found to be associated with large-scale chromatin reorganization in which decondensed chromatin fibers become reorganized and occupy the entire germinal vesicle and DAPI-bright chromocenters form a prominent heterochromatin ring around the nucleolus-like body, a configuration resembling the unique chromocenter organization observed in the nucleolus-precursor bodies of zygote-stage pronuclei. The mechanisms involved in remodeling the globular chromocenters of GV stage oocytes into a ring-like configuration remain to be determined. However, loss of chromatin-nucleolar interactions after Lamin B1 depletion may be an essential step contributing to this process. During physiological germinal vesicle breakdown in response to meiosis onset, the nuclear lamina is fragmented and the nucleolus is dispersed, losing its physical interaction with chromatin. In support of this hypothesis, recent studies indicate that the nucleolus is an active regulator of chromatin plasticity and global chromatin remodeling that can regulate chromocenter organization during ES differentiation ^35^. Our results indicate that Lamin B function regulates large-scale chromatin organization and nucleolar integrity in mouse oocytes and suggest that

Lamin B degradation and loss of chromatin-nucleolar interactions may contribute to the large-scale remodeling of chromocenters into a pronuclear-type configuration. Whether similar mechanisms operate following developmentally regulated Lamin B degradation during meiosis onset to induce large-scale remodeling of chromocenters in the zygote stage embryo remains to be formally tested. Collectively, our results provide evidence that support a working model (Figure 10) whereby acute depletion of Lamin B1 function induces a rapid loss of large-scale chromatin organization and nucleolar abnormalities in the GV stage oocyte. Notably, these changes are partially reversible. However, upon Lamin B1 re-expression, oocytes exhibit a premature remodeling of chromocenters into a pronucleus-like configuration. The functional impact of this striking nuclear architecture in the oocyte genome is underscored by the presence of genome instability in the form of nuclear blebbing or micronuclei that is associated with an increase in chromosome alignment errors and high incidence of chromosome instability during meiotic maturation observed in this study.

There is a significant gap in the current understanding of the mechanisms regulating hierarchical chromatin organization from the mesoscale (folding of DNA fibers spanning hundreds of nucleosomes) into chromatin nanodomains of approximately 200-300 nanometers ^7, 8, 46^, and the formation of large-scale heterochromatin domains spanning lengths of >1 Mb. Large-scale chromatin remodeling in pre-ovulatory oocytes is essential to confer pericentric heterochromatin (chromocenters) with a spatial conformation required for accurate chromosome segregation ^4, 11, 47^. However, little is known about how the process of heterochromatin formation may impact oocyte genome compartmentalization and the spatio-temporal regulation of gene expression during development and differentiation. Our results represent the initial analysis of heterochromatin domains in the mouse oocyte genome and provide evidence for the unique contributions of the nucleolus-like body following karyosphere formation and the nuclear lamina in the spatial organization of heterochromatin domains and nuclear architecture in the mammalian oocyte genome.

## Acknowledgements

This work was supported by research grants from the U.S. Department of Agriculture, National Institute of Food and Agriculture-National Institutes of Health dual-purpose grant (2020-67105-30882) to R. De La Fuente. Research in the author’s laboratory is also funded by the National Science Foundation Center for Cell Manufacturing grant (CMaT EEC-1648035) and a research grant from the American Society for Reproductive Medicine Research Institute to M. M. Viveiros.

## Methods

### Animals

All experiments were conducted in accordance with guidelines and following approval of Animal Use Protocols by the Institutional Animal Care and Use Committee (IACUC) of the University of Georgia. Female mice with a hybrid genetic background of C57BL/6/DBA were housed at ambient temperature (24-26°C) with a 12h light/dark light cycle and food and water provided *ad libitum* and used for oocyte collection between postnatal days 16 and 24.

### Oocyte collection and culture

Germinal vesicle (GV) stage oocytes were collected by ovarian follicular puncture 48h following administration of 5 IU gonadotropin (PMSG, Biovendor). Non-surrounded nucleolus, (GV) stage oocytes were obtained by ovarian collagenase digestion on post-natal day 16 ^47^. The obtained oocyte-cumulus complexes were transferred to minimal essential medium (MEM), supplemented with 3mg/ml bovine serum albumin (Sigma Aldrich, St.

Louis, MO) and milrinone (Sigma; 1 μg/ml) to prevent meiotic resumption. Surrounding cumulus cells were removed by gentle pipetting and denuded oocytes were maintained at 37°C in MEM/BSA plus milrinone under 5% CO_2_, 5%O_2_ and balanced N_2_ until subjected to the procedures outlined below.

### Immunofluorescence analysis

Denuded oocytes were fixed in 4% paraformaldehyde in phosphate buffered saline (PBS) solution, supplemented with 0.25% Triton X-100 for 30 min at 37°C and subsequently blocked in buffer containing 5% Fetal Bovine Serum, Antibiotic-Antimycotic and 0.01% Triton X-100 in PBS at 4°C overnight. Oocytes were immunolabeled with specific polyclonal antibodies directed against LaminB1 (abcam, ab229025, 1:200), Lamin A/C (ab227176, abcam), acetylated α-Tubulin (1:1000, T6793, Sigma Aldrich) and H3K9me3 (abcam, ab8898, 1:500) in blocking buffer overnight at 4°C as described previously ^48, 49^. Following serial washes in blocking buffer, the oocytes were incubated with specific Alexa Fluor 555- or -488-conjugated secondary antibodies (1:1000, Life Technologies, Eugene, OR) for 1h at 37°C. After a series of final wash steps in blocking buffer, DNA was counterstained with DAPI (4’,6-diamidino-2-phenylindole) and 0.2 uM YO-PRO^TM^-1 iodide (Invitrogen, Y3603) and either transferred to individual wells of optical bottom 96-well plates (Greiner Bio-One, Germany) for 3D imaging or mounted on glass slides for epifluorescence and SR-SIM imaging.

### Image acquisition, processing, and quantitative analyses

Epifluorescence image acquisition was conducted using a Leica DMRX/E fluorescence microscope (Leica Microsystems, Inc.) equipped with a HCX PLAN APO 40x/0.85 air, and with a PLAN APO 63x/1.20 water objective. Images were captured with a Leica DFC 350F camera using Openlab software 3.1.7 (Improvision) and image processing was performed using Photoshop 2.0 (Adobe) for linear adjustments and cropping of fluorescent images. No gamma adjustments were made. SR-SIM was performed on a Zeiss ELYRA S1 Super-resolution Microscope on an Axio Observer Z1 inverted microscope stand equipped with three laser lines: 405, 488, and 561 nm. Images were acquired using a 100X objective and were processed with ZEN 2.3 software for SR-SIM image stacking to generate maximum projections. Imaging data were subsequently analyzed by maximum intensity and 3D reconstructions using NIH Elements software (Nikon) as well as IMARIS image analysis software (Oxford Instruments) for quantitative analysis. Laser-scanning confocal microscopy and oocyte live-cell imaging was conducted as follows: 3-D stacks were acquired every 5 min for 5 h for chromocenter tracking and every 10 min for 2h for lamina displacement analysis using a Nikon Eclipse Ti-U laser-scanning confocal microscope equipped with a 40X objective lens following sequential (frame lambda) excitation of GFP fusion proteins or YO-PRO^TM^-1 with a 488 nm Coherent Sapphire laser and RFP fusion proteins or AlexaFluor 555 immunolabeling with a 561 Coherent Sapphire laser. DAPI fluorescence was detected using a 401nm Coherent Sapphire laser. Image acquisition was conducted using EZC1 3.91 software (Nikon). Live-cell imaging data were subsequently analyzed by maximum intensity and 3D reconstructions by using NIH Elements 4.0 software (Nikon) and the dynamics of subnuclear domains were compared.

Fluorescence intensity quantification and morphological measurements were performed using the multidimensional imaging capabilities of the Automated Measurements Module of NIS Elements 4.0 software (Advances Research, Nikon Instruments) on confocal Z-stacks of control and Lamin B1 depleted oocytes imaged using identical laser power and gain parameters. Similar thresholds were established for all images before transformation to binary layers and automated conversion to regions of interest (ROIs). The average fluorescence intensity per unit area (in arbitrary units) within the ROI as well as size-morphometric parameters (e.g., surface area/volume) was recorded for each individual oocyte before final average values were calculated for all experimental groups and replicates.

### In vitro transcription and Live cell imaging

To assess chromatin and nuclear lamina dynamics in live oocytes, capped mRNAs encoding fluorescently labeled Histone H2B-RFP, centromeric major satellite-specific TALENs, and LaminB1-EGFP were *in vitro* transcribed from linearized plasmids pGEMHE-H2B-RFP, pGEMHE-EGFP-LaminB1 (both Euroscarf, Frankfurt, Germany), and pTALYM3B15 (Addgene, cat# 47878) using T7 polymerase (Ambion mMessage mMachine kit) as described previously ^4^ and microinjected into the cytoplasm of oocytes 16h prior to live cell imaging. In brief, 10 pl capped mRNA of a 10 µM stock solution were microinjected into the cytoplasm of GV-intact oocytes in MEM medium containing 1 µg/ml milrinone. Following overnight incubation to allow for expression of fusion proteins, oocytes were washed and transferred to a micro drop of fresh MEM/BSA medium, supplemented with milrinone under mineral oil. Chromatin and lamina dynamics were monitored in real time by live-cell imaging and confocal microscopy in an environmental chamber with an atmosphere of 5% CO2, 5% O2, and 90% N2.

### Analysis of genome-wide nuclease-resistant heterochromatin domains (Protect-seq)

#### Sample collection, nuclease digestion and library preparation

To obtain a purified population of oocytes that exhibit the NSN chromatin configuration, growing oocytes were collected from female mice on postnatal day 17 using collagenase digestion of ovarian follicles as described previously ^47^. Oocytes that exhibit the SN chromatin configuration were obtained 48 h following gonadotropin stimulation of females on post-natal day 23 as described above. Denuded NSN and SN oocyte samples were subjected to removal of the zona pellucida using EmbryoMax Acidic Tyrode’s solution (EMD Millipore, cat# MR-004-D), recovered in MEM/BSA media supplemented with 10 μM milrinone. Groups of (n=100) oocytes were transferred to micro centrifuge tubes, washed twice with PBS following centrifugation at 600G for 5 min, flash-frozen in liquid nitrogen and stored at -80^0^C. In situ, nuclease resistant chromatin digestion followed by DNA sequencing ^18^ was adapted for use in mouse oocytes as follows. Upon sample thawing, oocytes were re-suspended in 100 μl of freshly made 1% PFA and incubated for 10 minutes at room temperature before supplementation with 25 μl 2.5M glycine to quench fixation. The samples were kept at room temperature for 5 minutes before an additional 15-minute incubation on ice. Oocytes were centrifuged at 600g for 5 min and then washed twice with 200 μl of PBS under visual observation. Oocyte pellets were then re-suspended in 200 μl of cold lysis buffer supplemented with 1X Proteinase Inhibitor (Active Motif, cat# 100546) and incubated on ice for 15 minutes. After addition of 2 μl of 10% SDS, the samples were heated to 65°C for 10 minutes before transfer to ice. All samples were then supplemented with 20 μl of 10% Tx-100, 0.55 μl 1M MgCl2, 4.5 μl 100mM CaCl2, 5 μl Micrococcal Nuclease (MNase, NEB, cat# M0237S) and 5 μl DNase (Invitrogen, cat# AM2238) and incubated at room temperature for 1h. At the end of the incubation period, 2 μl of RNAse A (Thermo Scientific, cat# EN0531) was added to the samples before a 30-minute incubation at 37°C. Finally, the samples were centrifuged at 2000 g for 5 minutes and washed twice with lysis buffer before re-suspension in 100 μl stop buffer supplemented with 2 μl of Proteinase K and overnight incubation at 65°C. Nuclease resistant (inaccessible chromatin) was purified using the NEB Monarch PCR & DNA Cleanup Kit (NEB, cat# T1030S). Libraries were prepared following End Repair, dA-Tailing and adaptor ligation according to manufacturer’s instructions using the NEB Next Ultra II DNA Library Preparation Kit (NEB, cat# E7645S) and quantified using Qubit analysis qPCR (NEB Next Library Quant kit, NEB, cat# E7630L) prior to Illumina 2X150bp sequencing to generate paired-end reads.

#### Processing of Protect-seq libraries and identification of nuclease-protected heterochromatin domains

Raw paired-end sequencing reads were trimmed to remove adapters and low-quality bases using fastp and aligned to the mouse mm10 genome using BWA. Aligned reads were converted to BAM format, sorted and indexed with SAMtools. Reads overlapping problematic mm10 blacklist regions were removed before downstream analysis ^50, 51^.

Genome-wide coverage tracks were generated from filtered BAM files using deepTools and normalized for sequencing depth. Normalized tracks were converted to bedGraph format and broad protected regions were called independently for each biological replicate using MACS2. Replicate-level protected regions from NSN and SN oocytes were then combined and merged with BEDTools to generate a union set of nuclease-protected domains, which was used for downstream comparison between oocyte stages and for browser-track visualization. Genes associated with protected domains were annotated using UROPA with GENCODE mouse gene annotations, using the nearest transcription start site where appropriate ^52-55^.

#### Differential analysis of protected heterochromatin domains

To compare protected heterochromatin domains between NSN and SN oocytes, reads mapping to the merged union set of protected domains were counted using featureCounts from the R-subread package. Domains with low read support across the biological replicates were removed prior to differential analysis. Count matrices were analyzed with DESeq2 using oocyte developmental stage as the experimental variable. Variance-stabilized counts were used for principal-component analysis and sample-level comparisons, whereas differential protected-domain enrichment was assessed from the DESeq2 output and classified according to the fold-change and significance thresholds used for the final protected-domain calls ^56, 57^. This analysis was used to distinguish shared NSN/SN domains from regions showing increased protected signal in SN oocytes, including the broad SN-specific domains described in the results section.

### Integration with H3K9me3 genome-wide occupancy in the oocyte genome

Published oocyte and preimplantation embryo H3K9me3 ChIP-seq data were reprocessed in parallel to compare nuclease-protected domains with broad H3K9me3-marked heterochromatin domains during the oocyte-to-embryo transition ^27^. Briefly, public H3K9me3 reads were trimmed, aligned to mm10, filtered and converted to normalized coverage tracks using the same general strategy as for the Protect-seq data. For developmental H3K9me3 comparisons, replicate tracks were averaged, broad H3K9me3-enriched regions were called, merged across stages, and tiled into uniform windows before signal quantification. H3K9me3 signal was then summarized over these regions using deepTools, and k-means clustering was used to identify groups of domains with oocyte-specific or developmentally dynamic H3K9me3 enrichment ^27, 53^.

### Identification of nucleolar-associated domains

Nucleolar-associated domains were identified using NADfinder, which was developed for the detection of nucleolus-associated genomic domains from enrichment over genomic input/background libraries ^29^. For this analysis, filtered NSN or SN Protect-seq BAM files were analyzed as the enriched fraction, and published genomic DNA fully-grown oocyte input libraries were used as genomic background. The background datasets were SRR10721808 and SRR10721810, corresponding to FGO input replicate libraries from Ishiuchi et al. (2021) ^58^. Reads were counted in sliding genomic windows across the mm10 genome, Protect-seq-to-input log-ratio signals were calculated, smoothed by chromosome, and broad enriched intervals were called with NADfinder. The resulting NSN and SN-NAD intervals were exported as BED files and used to calculate total NAD number, cumulative NAD size per chromosome, and the fraction of the genome associated with NADs in each stage of oocyte development ^29, 58^. NADs were then compared with Protect-seq-defined heterochromatin domains by interval overlap and by genome-browser inspection at representative loci. This analysis was used to identify protected domains already associated with NADs in NSN oocytes, as well as regions acquiring NAD signal in SN oocytes, consistent with the formation of the peri-nucleolar heterochromatin compartment during karyosphere formation.

### GO and KEGG enrichment analysis

Genes associated with protected heterochromatin domains, SN-enriched protected domains and NADs were analyzed for functional enrichment using clusterProfiler in R ^59^. Gene Ontology Biological Process terms and KEGG pathways were tested using the appropriate mouse gene annotations, and enriched categories were summarized and plotted for the top-ranked terms after multiple-testing correction. GO enrichment was used to identify developmental and morphogenesis-related gene categories associated with NSN and SN NADs, whereas KEGG analysis was used to examine metabolic and chromatin-associated pathways enriched among genes located in SN-specific protected domains (The Gene Ontology Consortium, 2021) ^60^.

### Lamin B1 proteasomal depletion using Trim21

For acute Lamin B1 degradation in oocytes, recombinant Trim21 was overexpressed by microinjecting 10 pL *in vitro* transcribed mRNA into the oocyte cytoplasm ^19^ and incubation overnight to allow for protein expression before antibody microinjection on the following morning. Antibody microinjection into mouse oocytes was performed using a rabbit recombinant monoclonal Lamin B1 antibody (azide and BPA free, ab239399, abcam) following dilution and centrifugation at 14,000 rpm for 15 minutes at 4°C. Antibody microinjection into oocytes was performed using an Eppendorf micromanipulator and Eppendorf Femto-jet system mounted on a Nikon Eclipse Ti-U laser scanning confocal microscope.

### In vitro fertilization

Zygote-stage embryos were generated by IVF ^61^ following treatment of female mice with 5 IU pregnant mare serum gonadotrophin (EMD Biosciences, San Diego, CA, USA) followed by 5 IU human Chorionic Gonadotrophin (EMD Biosciences) 44–48 h later to promote ovarian follicle development and ovulation. For IVF, cumulus-enclosed oocyte complexes (COCs) were recovered from the oviducts approximately 16 h post hCG treatment. The COCs were combined with sperm of a single male in micro-droplets of minimal essential medium (MEM) supplemented with 3 mg/mL bovine serum albumin (BSA, Sigma Aldrich, St. Louis, MO, USA). After a 4 h culture, the presumptive zygotes were rinsed three times in fresh media then transferred to 100 µL MEM micro-droplets under oil for 4 hours at 37 °C under an atmosphere of 5% O_2_, 5% CO_2_ and 90% N_2_ to decondense pronuclear chromatin. Zygotes (8h post-fertilization) were then fixed in 4% PFA, 0.25% Tx100 for 1h at 37 °C, washed and blocked in PBS, 5% FBS, 0.01% Tx100.

### Statistical Analysis

Data is presented as the mean of at least three independent experiments; variation among replicates is presented as the standard deviation (SD). Comparison of all pairs was conducted using two-sided parametric and nonparametric tests (Mann–Whitney or unpaired *t*-test) according to the sample distribution (D’Agostino-Pearson) with GraphPad Prism 10 software. Analysis of variance was conducted using one-way ANOVA with Tukey’s multiple comparison tests. Differences were considered significant when *P* < 0.05 and *P* values are indicated. The coefficient of variation was determined as a measure of the relative dispersion of fluorescence intensities pixel values around the mean fluorescence intensity of a region of interest. Box plots depict the median value as well as upper and lower quartiles with whiskers representing the minimum and maximum values observed. Dot plots show individual observations as dots as well as the mean with whiskers representing the SD.

## Author Contributions

CB performed live-cell imaging experiments, contributed to the analysis of protect-seq data, description of methods and figure preparation. X.Z. conducted protect-seq data analysis, in silico DNA sequence alignment studies and contributed with description of methods and figure preparation. MV contributed with the experimental design and manuscript writing as well as the classification of chromosome segregation patterns and meiotic spindle formation. R.D.L.F. conceived and designed experiments, contributed with protect-seq and NAD analysis, wrote the manuscript and supervised the research.

## Declaration of Interests and Data Availability

The authors declare no competing interests. The datasets generated during the current study will be deposited in the NCBI’s Gene Expression Omnibus repository under a persistent web link or DOI. All other data that support the findings of this study will be available from the corresponding author upon reasonable request.

## Ethics Statement

All components of the research were granted ethical approval by the Institutional Animal Care and Use Committee (IACUC) at the University of Georgia, USA. Approval # D16-00276. All experiments were conducted in accordance and full compliance with IACUC guidelines.

## Clinical Trial

Not applicable

## Figure Legends

**Supplemental Figure 1.**
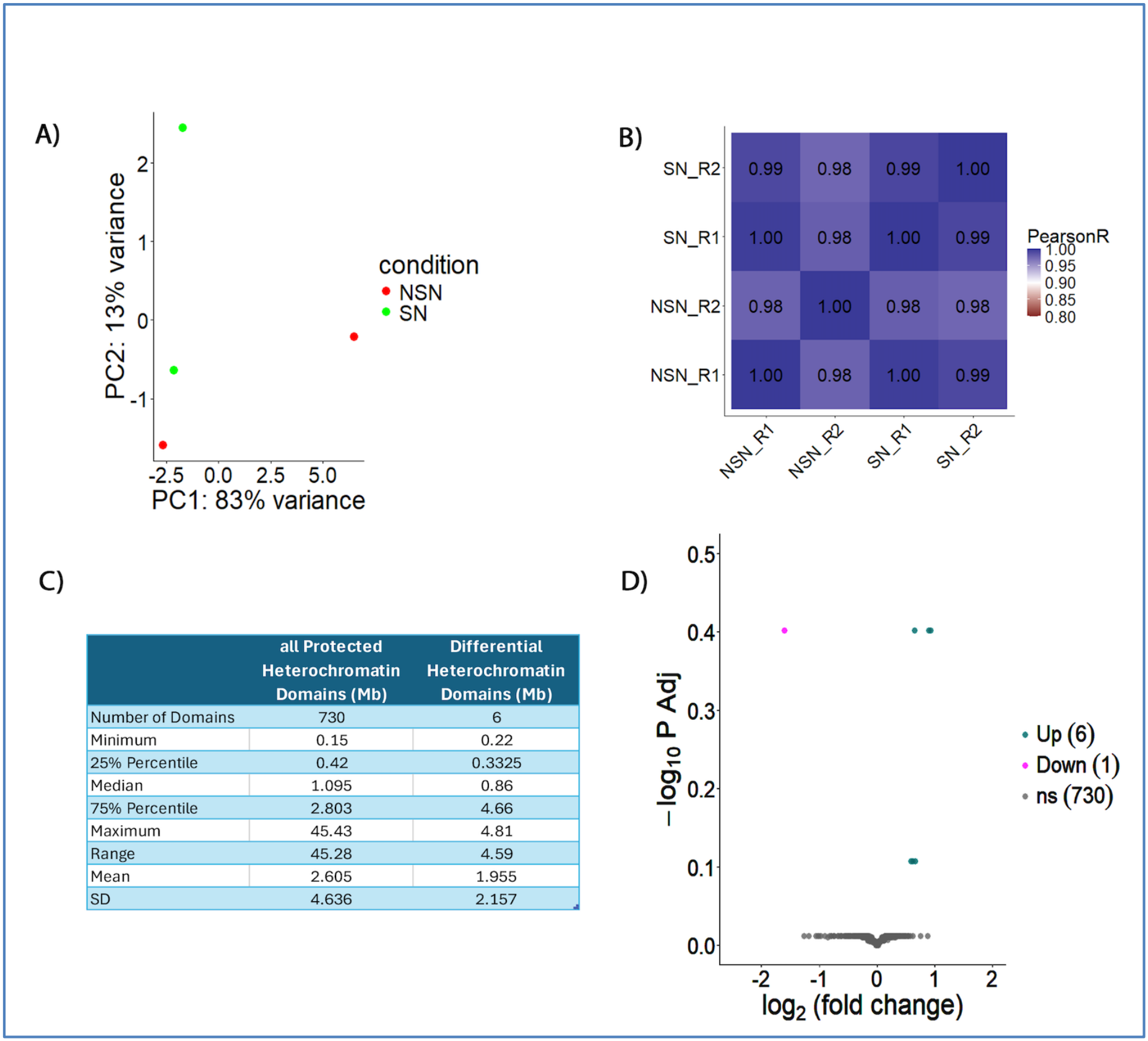
Protect-seq analysis quality controls and supporting data. **(A)** Principal component analysis of protected domains in non-surrounded nucleolus (NSN) and surrounded nucleolus (SN) oocytes. **(B)** Pearson correlation between replicates. **(C)** Nuclease-protected heterochromatin domain statistical analysis values. **(D)** Volcano plot representing hyper-(up/blue) and hypo-(down/red) protected regions/domains in SN oocytes.

**Supplemental Figure 2.**
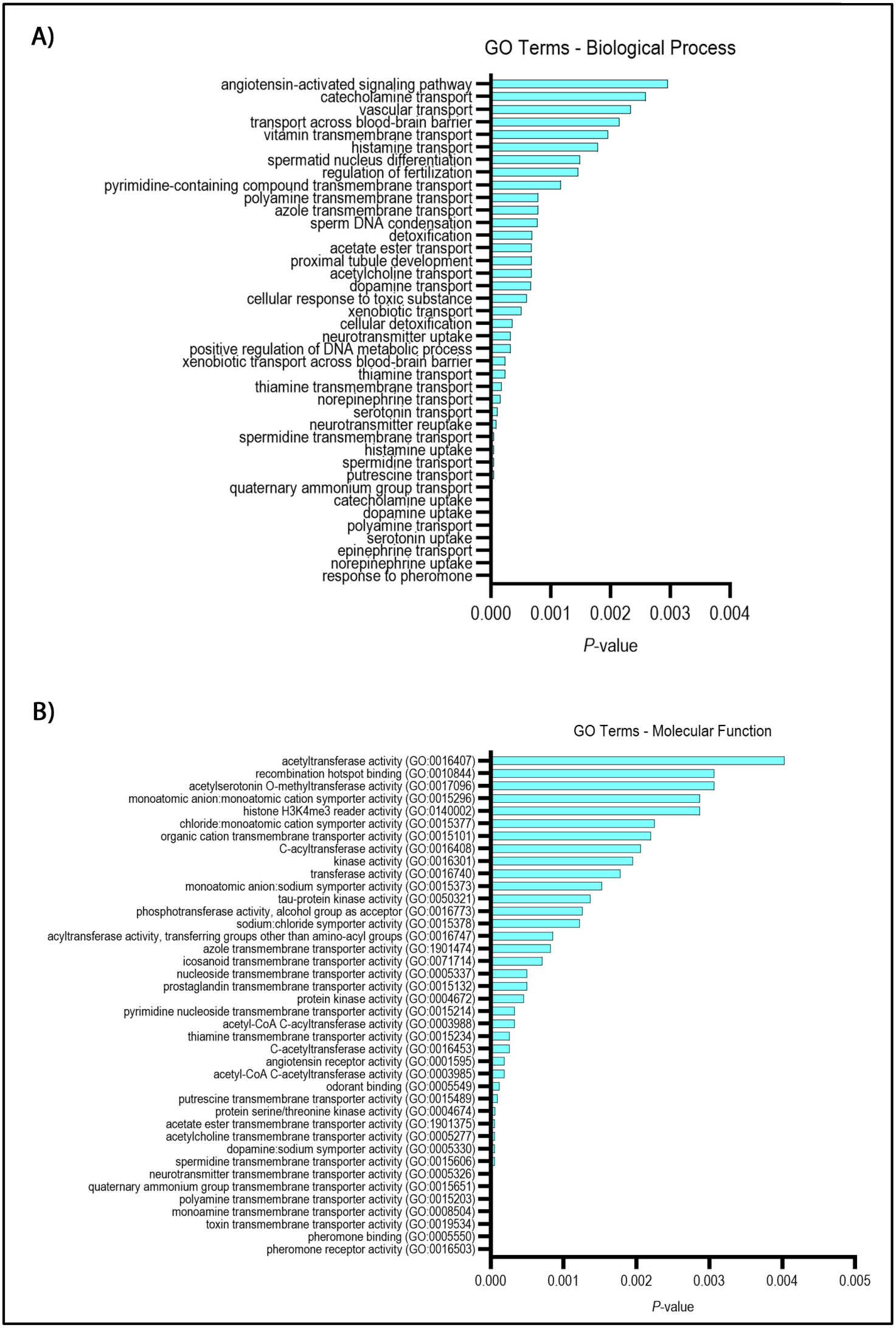
Functional annotation and gene ontology (GO) analysis of protected heterochromatin domains in SN oocytes. **(A)** Biological Process GO Terms for SN hyper protected domains. **(B)** Molecular Function GO Terms for SN hyper protected domains.

**Supplemental Figure 3.**
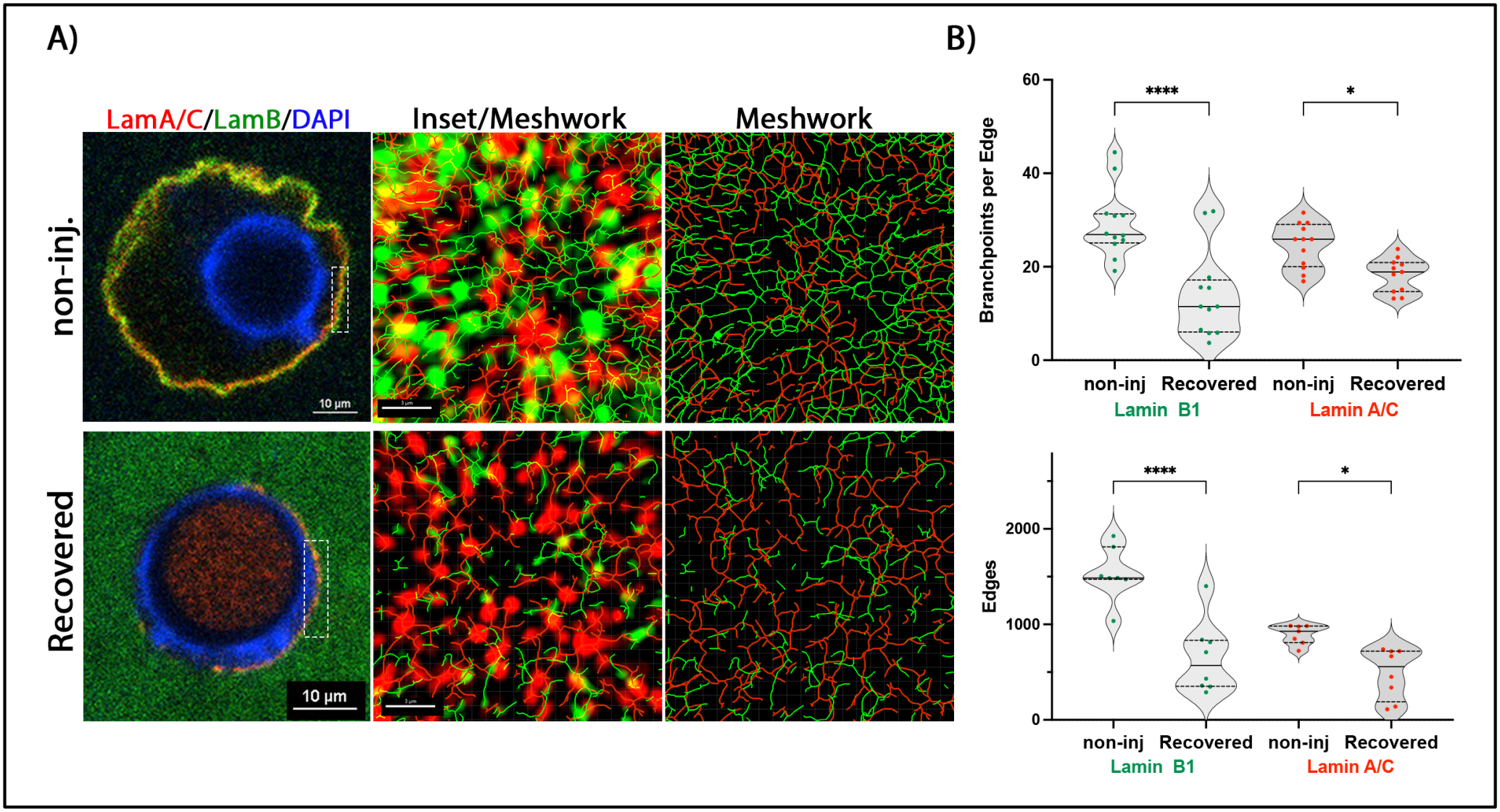
Lamin meshwork analysis following recovery of Lamin B1 expression in germinal vesicle stage oocytes. **(A)** SR-SIM images of Lamin A/C (red) and Lamin B1 (green) immunolocalization patterns in non-injected control oocytes (top panel) and oocytes recovered from Lamin B depletion exhibiting a PN-like chromatin structure (lower panel). The inset represents super resolved nuclear lamina composition and the corresponding computational meshwork analysis conducted using IMARIS. **(B)** The meshwork analysis indicates both a significant (P<0.05) reduction in the number of edges as well as the number of branchpoints per edge in recovered oocytes with PN-like chromatin structure indicating compromised structure of the nuclear lamina.

**Supplemental Table 1.** List of annotated genes mapping to Surrounded Nucleolus (SN-specific) protected heterochromatin domains in the oocyte genome. This table lists annotated genes mapping to NSN- as well as SN-hyper protected chromosomal domains. Note, a single gene maps to the sole hyper protected domain in NSN oocytes (X chromosome).

| **Annotated genes mapping to NSN-hyperprotected domains** | **Annotated genes mapping to SN-hyperprotected domains** |  |  |  |  |  |
| **chrX** | **chr3** | **chr7** | **chr17-I** | **chr17-II** | **chrX-I** | **chrX-II** |
|---|---|---|---|---|---|---|
| 4932411N23Rik | N/A | Vmn1r149 | Pisd-ps2 | Park2 | Gm10488 | Asmt |
|  |  | Gm10665 | LOC108168313 | Gm41525 | E330016L19Rik |  |
|  |  | Vmn1r151 | Scaf8 | D17Ertd648e | Gm42100 |  |
|  |  | Vmn1r152 | Gm34035 | LOC108168354 | Gm14632 |  |
|  |  | Gm8677 | Tiam2 | Agpat4 | LOC105246900 |  |
|  |  | Gm4201 | Tfb1m | Map3k4 | Gm42182 |  |
|  |  | Gm4565 | Cldn20 | LOC108168355 | Gm10487 |  |
|  |  | Vmn1r155 | 1700102H20Rik | 4732491K20Rik | Gm42183 |  |
|  |  | Gm8693 | Gm34155 | Gm41527 | Gm21447 |  |
|  |  | Gm4567 |  | Plg | Gm31556 |  |
|  |  | Vmn1r157 |  | Slc22a3 | LOC108168466 |  |
|  |  | Vmn1r158 |  | C030013G03Rik | Gm2784 |  |
|  |  | Vmn1r159 |  | Slc22a2 | Gm2777 |  |
|  |  | Vmn1r160 |  | Slc22a1 | Spin2e |  |
|  |  | Gm8708 |  | Igf2r | Gm21608 |  |
|  |  | Gm4214 |  | Airn | Gm21637 |  |
|  |  | Gm4216 |  | Mas1 | LOC108168498 |  |
|  |  | Vmn1r163 |  | Mrgprh | Gm21645 |  |
|  |  | Gm8720 |  | Pnldc1 | Gm5923 |  |
|  |  | Gm10662 |  | Mrpl18 | Gm2799 |  |
|  |  | Vmn1r165 |  | Tcp1 | Gm21466 |  |
|  |  | Vmn1r166 |  | Snora20 | Gmcl1l |  |
|  |  | Gm6902 |  | Acat3 | Gm5926 |  |
|  |  | Nlrp4e |  | Acat2 | Gm21951 |  |
|  |  | Nlrp5 |  | Wtap | Gm21657 |  |
|  |  | Vmn1r167 |  | Sod2 | Gm2825 |  |
|  |  |  |  | Gm36117 | Gm2837 |  |
|  |  |  |  | Gpr31b | Gm2863 |  |
|  |  |  |  | Gm36226 | Gm2854 |  |
|  |  |  |  | Tcp10b | LOC100862179 |  |
|  |  |  |  | Gm11166 | Gm2913 |  |
|  |  |  |  | Unc93a | Gm15281 |  |
|  |  |  |  | Gm36277 | Gm2927 |  |
|  |  |  |  | Gm36798 | Gm2933 |  |
|  |  |  |  | Gm36684 | LOC108168467 |  |
|  |  |  |  | Gm10512 | Gm2964 |  |
|  |  |  |  | Smok2a | Gm21681 |  |
|  |  |  |  | Smok2b | LOC108168468 |  |
|  |  |  |  | Gm36589 | Gm21699 |  |
|  |  |  |  | Gm36537 |  |  |
|  |  |  |  | Tcp10c |  |  |
|  |  |  |  | Rnu6 |  |  |
|  |  |  |  | 2700054A10Rik |  |  |
|  |  |  |  | Smok4a |  |  |
|  |  |  |  | Gm41530 |  |  |
|  |  |  |  | Tcte2 |  |  |
|  |  |  |  | Mllt4 |  |  |
|  |  |  |  | Gm7168 |  |  |
|  |  |  |  | Gm33889 |  |  |
|  |  |  |  | Gm7356 |  |  |
|  |  |  |  | Gm34107 |  |  |
|  |  |  |  | Gm7358 |  |  |
|  |  |  |  | 4930488N24Rik |  |  |
|  |  |  |  | Gm34426 |  |  |
|  |  |  |  | Dact2 |  |  |
|  |  |  |  | Gm34510 |  |  |
|  |  |  |  | Gm41531 |  |  |
|  |  |  |  | Gm34772 |  |  |
|  |  |  |  | Gm34567 |  |  |
|  |  |  |  | Smoc2 |  |  |
|  |  |  |  | 4930474M22Rik |  |  |
|  |  |  |  | Gm38551 |  |  |
|  |  |  |  | Gm34916 |  |  |
|  |  |  |  | Thbs2 |  |  |
|  |  |  |  | Wdr27 |  |  |
|  |  |  |  | 1600012H06Rik |  |  |
|  |  |  |  | Phf10 |  |  |
|  |  |  |  | LOC106740 |  |  |
|  |  |  |  | Gm3417 |  |  |
|  |  |  |  | 9030025P20Rik |  |  |
|  |  |  |  | Gm3255 |  |  |
|  |  |  |  | Gm3448 |  |  |
|  |  |  |  | Gm3435 |  |  |
|  |  |  |  | Tcte3 |  |  |
|  |  |  |  | Ermard |  |  |
|  |  |  |  | Gm35343 |  |  |
|  |  |  |  | Gm41532 |  |  |
|  |  |  |  | Gm35203 |  |  |
|  |  |  |  | Gm35455 |  |  |
|  |  |  |  | Gm35502 |  |  |
|  |  |  |  | Gm5091 |  |  |
|  |  |  |  | Gm35576 |  |  |
|  |  |  |  | Gm10510 |  |  |
|  |  |  |  | Dll1 |  |  |
|  |  |  |  | Fam120b |  |  |
|  |  |  |  | Psmb1 |  |  |
|  |  |  |  | Tbp |  |  |
|  |  |  |  | Pdcd2 |  |  |
|  |  |  |  | Prdm9 |  |  |
|  |  |  |  | 4933401D09Rik |  |  |
|  |  |  |  | LOC108168347 |  |  |
|  |  |  |  | Chd1 |  |  |
|  |  |  |  | Rgmb |  |  |
|  |  |  |  | Gm41533 |  |  |

**Supplemental Movie 1 Chromatin-lamina contacts and mobility in live NSN GV oocytes.** GV stage oocyte with NSN chromatin configuration. Composite live cell imaging sequence of an oocyte expressing recombinant H2B-RFP (red) to label chromatin and LaminB-EGFP (green) to visualize the nuclear lamina. Time interval of 10 min for a total duration of 2h. Note the extensive chromatin-lamina contacts at this stage of oocyte development as well as the limited mobility the nuclear lamina.

**Supplemental Movie 2 Chromatin-lamina contacts and mobility in live SN GV oocytes.** GV stage oocyte with SN chromatin configuration. Composite live cell imaging sequence of an oocyte expressing recombinant H2B-RFP (red) to label chromatin and LaminB-EGFP (green) to visualize the nuclear lamina. Time interval of 10 min for a total duration of 2h. Note the limited chromatin-lamina contacts following the formation of a pronounced karyosphere in SN oocytes as well as the hypermobility the nuclear lamina.

**Supplemental Movie 3 Chromatin-lamina contacts in immunolabeled GV stage oocyte with NSN chromatin configuration.** Z-stack rendering of composite confocal microscopy (40X) images following immunolabeling with an anti-Lamin B1 antibody (red) and chromatin labeling using nucleic acid dye Yo-Pro1 (green). Z-stack interval of um. The scale bar represents 10μm. Oocyte fixation preserves the patterns of chromatin-lamina configurations observed by live-cell imaging of NSN oocytes with chromatin extending throughout the entire nucleoplasm and the presence of extensive contacts with the nuclear lamina.

**Supplemental Movie 4 Chromatin-lamina contacts in immunolabeled GV stage oocyte with SN chromatin configuration.** Z-stack rendering of composite confocal microscopy (40X) images following immunolabeling with an anti-Lamin B1 antibody (red) and chromatin labeling using nucleic acid dye Yo-Pro1 (green). The scale bar represents 10 μm. Oocyte fixation preserves the patterns of chromatin-lamina interactions observed by live cell imaging of SN oocytes with chromatin forming a prominent karyosphere and interchromatin spaces while establishing only limited contacts with the nuclear lamina.

**Supplemental Movie 5 Live-cell-imaging of chromocenter mobility in NSN oocytes.** Composite image of confocal microscopy (40X) following expression of a recombinant fluorescent TALE effector labeling major satellite DNA (green) and RFP-H2B (red). Individual chromocenter trajectories were tracked for a period of 5 hours and their speed (μm/sec; dashed line) and total path length (μm; continuous line) were quantified. Lines of different color represent different chromocenters.

**Supplemental Movie 6 Live-cell-imaging of chromocenter mobility in SN oocytes.** Composite image of confocal microscopy (40X) following expression of a recombinant fluorescent TALE effector labeling major satellite DNA (green) and RFP-H2B (red). Individual chromocenter trajectories were tracked for a period of 5 hours and their speed (μm/sec; dashed line) and total path length (μm; continuous line) were quantified. Lines of different color represent different chromocenters. Note the presence of globular chromocenters.

**Supplemental Movie 7 3-Dimensional surface rendering animation of a non-injected control oocyte**. Immunolabeling with Lamin B1 (yellow) and Yo-Pro1 (green) using IMARIS. Note the characteristic chromatin configuration of SN oocytes and the limited lamina contacts.

**Supplemental Movie 8 3-Dimensional surface rendering animation of a Mock injected oocyte**. Immunolabeling with Lamin B1 (yellow) and Yo-Pro1 (green) using IMARIS. Note the characteristic chromatin configuration of SN oocytes and the limited lamina contacts

**Supplemental Movie 9 3-Dimensional surface rendering animation of a Lamin B1-depleted oocyte**. Immunolabeling with Lamin B1 (yellow) and Yo-Pro1 (green) using IMARIS. Note the striking chromatin collapse and lack of Lamin B1 label.

**Supplemental Movie 10 IMARIS 3-Dimensional surface rendering animation of an oocyte that recovered from Lamin B1-depletion and formed a PN-like chromatin structure.** Immunolabeling using an anti-Lamin B1 antibody (yellow) and Yo-Pro1 (green). Note the pronounced blebbing of the nuclear membrane and the chromatin protrusion extending into a single large evagination.

**Supplemental Movie 11 Live-cell imaging time series of an oocyte undergoing Lamin B1 depletion and subsequent recovery.** Time interval of 20 minutes for a total duration of 12h. Chromatin is labeled with H2B-RFP (red). Note the progressive chromatin collapse, nucleolar extrusion from chromatin followed by the reformation of a karyosphere around the nucleolus and the establishment of a PN-like chromatin configuration.

